# Engagement of a class B1 GPCR by β-arrestin-2

**DOI:** 10.64898/2026.12.10.772737

**Authors:** Brian P. Cary, Tae Wook Kim, George Christopoulos, Ghizal Siddiqui, Darren J. Creek, Samuel H. Gellman, Patrick M. Sexton, Denise Wootten

**Author notes:** Corresponding author. (B.P.C.); (D.W.) (P.M.S.).

## Abstract

The two beta-arrestins (βarr-1/2) are key coupling partners and regulators for nearly all G protein-coupled receptors (GPCRs). However, structural information for GPCR-arrestin interactions is limited, particularly for βarr-2. Here, we determined a cryo-electron microscopy structure of βarr-2 in a core-engaged complex with a prototypical class B1 GPCR, the parathyroid hormone receptor-1 (PTH1R). Compared to structures with G proteins, the βarr-2 bound PTH1R had differences in the geometry of the receptor’s transducer binding pocket and the conformational heterogeneity of the complex. Our microscopy data also enabled structural characterisation of a transducer-free PTH1R, captured in an active-like state. Functional studies revealed that arrestins modulate peptide binding at PTH1R, and this allosteric communication is distinct from that of a G protein. Our results elucidate differences between arrestin and G protein engagement and inform pathways for biased agonist development.

## Introduction

GPCRs form the most abundant family of cell surface receptors and are involved in nearly every physiological process^1^. GPCRs transmit signals primarily using their eponymous coupling partners, G proteins, but other partner proteins play crucial roles in signal transduction and regulation. Arrestin proteins are a critical member of these secondary partners, collectively engaging most of the >800 GPCRs in humans. There are four mammalian arrestins (arrestin 1-4), but only the two beta-arrestins (βarr-1 and βarr-2, also named arrestin-2 and arrestin-3) are widely expressed across different tissues. Arrestins are typically recruited to activated receptors following phosphorylation by G protein receptor kinases (GRKs) and are named for their ability to halt signaling. However, arrestins have a rich repertoire of signaling and trafficking roles.^1^

PTH1R is a class B1 GPCR, an important regulator of calcium and phosphate homeostasis, and a target for the treatment of osteoporosis.^2^ PTH1R is activated by two polypeptide hormones, parathyroid hormone (PTH) and parathyroid hormone-related protein (PTHrP), which bind to PTH1R’s large extracellular domain (ECD) and subsequently engage its transmembrane domain (TMD) to trigger receptor activation.^3^ PTH1R primarily couples to the G protein, Gs, stimulating the production of cyclic adenosine monophosphate (cAMP). To understand the molecular basis of PTH1R activation, we and others have determined cryo-EM structures of Gs-coupled PTH1R in complex of a range of agonists, including PTH(1-34) and PTHrP(1-36).^4–9^ Indeed, hundreds of cryo-EM structures of G protein-bound GPCRs have been determined, including for all 15 class B1 GPCRs.^10^ Despite the critical importance of GPCR-arrestin signalling axes, structural investigations into arrestin-coupled GPCRs have been far more limited, and structures with βarr-2 are rarer still. Knockout studies in mice suggest a degree of compensatory activity between βarr-1 and -2,^11^ but there is a substantial body of evidence supporting differences between the two paralogs.^12–16^ Here, we used a modified version of PTHrP(1-36), designated SPT (Figure S1),^6^ to determine a cryo-EM structure of βarr-2 engaged with the TMD of PTH1R (i.e. “core-engaged”). Our data reveals dynamics at the transducer interface and conformational alterations compared to our previously determined SPT-bound PTH1R Gs-coupled structure.^6^ Furthermore, SPT enabled determination of a structure of the PTH1R in a transducer-free state, which unexpectedly exhibited an active-like conformation similar to transducer bound PTH1R. Finally, SPT showed preference in binding assays for arrestin-associated receptors compared to the G protein associated states, providing evidence that arrestins and G proteins have distinct modes of allosteric communication across the receptor.

## Results

### A complex of PTH1R with βarr-2

Compared to G protein-bound GPCR complexes, preparing biochemical samples of GPCR-arrestin complexes suitable for cryo-EM structure determination is more challenging, so we took a number of steps to enhance the biochemical stability of the assembly. We applied nanobit tethering between the receptor and arrestin to reduce dissociation.^17^ Lgbit and Hibit, two nanobit tethering components that have high affinity for one another, were fused to human PTH1R’s C-terminus and βarr-2’s N-terminus, respectively. Lgbit and Hibit were attached using long, flexible linkers (26 residues and 8 residues, respectively) to avoid conformational restriction. To increase the likelihood of capturing a core-engaged complex, we expressed and purified a truncated version of human βarr-2 (including residues 1-379) that lacks its autoinhibitory C-terminal tail.^18,19^ We co-expressed Lgbit-fused PTH1R and GRK5 in insect cells, and we treated the cell lysate with agonist, adenosine triphosphate (ATP) and a phosphatidylinositol 4,5-bisphosphate (PIP2) analogue to promote GRK5 association and activation^20^ and hence induce receptor phosphorylation. The agonist used was a modified version of PTHrP, designated SPT^6^ (also designated peptide 14^21^), that shows an increased ability to recruit arrestins in cell-based assays.^21^ Purified βarr-2 and an antibody fragment that binds active arrestins, Fab7,^22^ were added to cell lysate to form the complex. Affinity enrichment, followed by size-exclusion chromatography, provided a biochemically homogenous sample that was subjected to single-particle cryo-electron microscopy using a 200 kV instrument (Figure S1).

After initial stages of single-particle cryo-EM data processing, we identified ∼10^6^ particles containing βarr-2, PTH1R, and Fab7 from 2D-classification (Figure S2). A consensus refinement of this particle stack resulted in a map with a nominal resolution of 3.1 Å, but the map was of visibly poor quality, which we hypothesized to be a result of conformational heterogeneity (Figure S3). Focused refinement of βarr-2 and Fab7 improved resolution to 2.8 Å and enhanced map quality for this region (Figure S3). Subsequent 3D-classification focused on the receptor confirmed our hypothesis of conformational heterogeneity (Figure S3). While the resulting classes were still unsuitable for atomic model building, they provided insights into the flexibility of the core-engaged configuration, revealing apparent, continuous rocking motion of PTH1R relative to βarr-2 (Figure 1A). The two most dissimilar maps that we generated from this 3D-classification showed a ∼3 nm deflection relative to each measured from the apex of the ECD (Figure S4). In contrast, similar analysis of the Gs-bound structure of PTH1R with SPT^6^ showed ECD deflections of ∼2 nm (Figure S4). This suggests that PTH1R interacts with βarr-2 in a less homogenous manner compared to G proteins. Additional classification and focused refinement steps were used to generate a composite map with sufficient features to enable modelling for much of the complex (Figure 1B, S3, Table S1).

**Figure 1:**
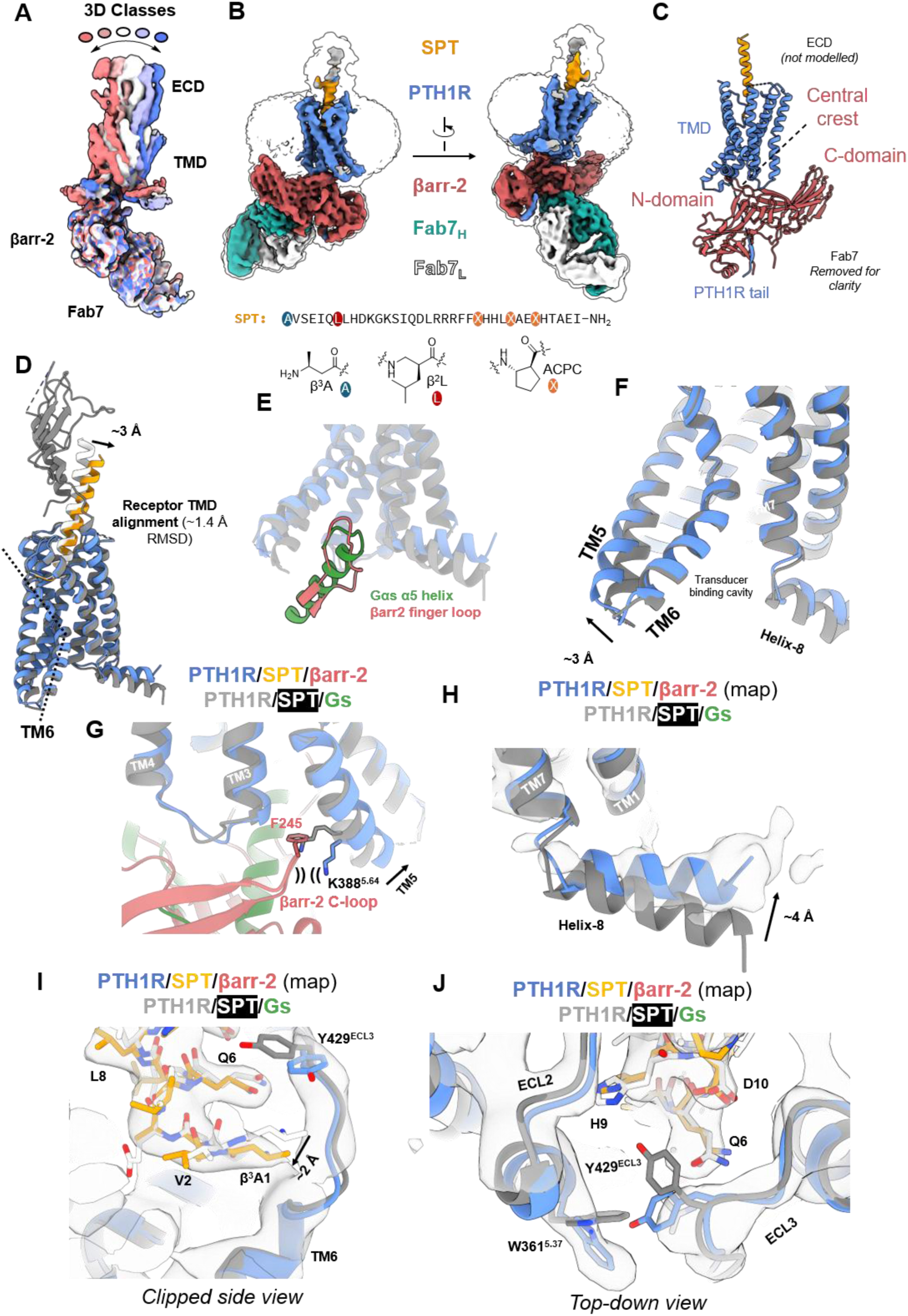
(A) Five aligned cryo-EM maps of the PTH1R/βarr-2/Fab7 following 3D classification showing conformational heterogeneity. The circles show the approximate locations of apexes of the PTH1R ECD in maps with corresponding colors. (B) A composite map of the PTH1R/βarr-2 with features colored according to the key. The sequence of SPT is shown below, with chemical structures of unnatural amino acids. (C) A model of the PTH1R/βarr-2 with select features labelled. (D) An alignment of the SPT-bound PTH1R structures in the Gs- vs βarr-2-coupled states (PDBs 25NV and XXXX). Chains are colored according to the key. The distance shown for SPT was estimated by measuring between models’ Leu27 C-alpha atoms. The dotted lines are drawn to guide the eye to the kink in TM6. (E) A closer image of the transducer PTH1R binding pocket comparing the engagement of the Gαs α5 helix (green) or the finger loop of βarr-2 (red). (F) An alignment of the SPT-bound PTH1R models showing the difference in the transducer pocket when bound to Gs (gray) vs βarr-2 (blue). The distance in TM5 was estimated by measuring between models’ Arg390 C-alpha atoms. (G) The aligned models of PTH1R bound to βarr-2 or Gs showing a hypothetical clash between βarr-2’s C-loop and the Gs-bound TM5 conformation. (H,I,J) An alignment of the SPT-bound PTH1R coupled to βarr-2 or Gs. The translucent surface shows the cryo-EM map of PTH1R bound to βarr-2. Features are colored according to the key, and select components are labeled. (H) Helix-8 conformations are shown. The distance in helix-8 was estimated by measuring between the models’ Ser475 C-alpha atoms. (I) A side view of the orthosteric binding pocket. The distance for SPT was estimated by measuring between B3A C-alpha atoms. (J) A top view of the orthosteric binding pocket.

In the core-engaged complex, the PTH1R TMD primarily engages with features in the central crest of βarr-2 (Figure 1C). PTH1R adopts the canonical active-state conformation observed when Gs is bound,^10^ with a distinctive kink in TM6 that enables access to the intracellular-facing cavity of the receptor (Figure 1D). The receptor transmembrane backbone adopts a broadly similar configuration to the Gs-bound active state structure (1.4 Å RMSD, Figure 1D), with the finger loop of βarr-2 occupying much of the same footprint as the α5 helix of Gαs (Figure 1E). This comparison provides structural evidence that βarr-2 can sterically occlude G protein binding at PTH1R. However, roles of arrestins in PTH1R function go beyond their canonical activity of blocking G protein engagement, as PTH1R can simultaneously recruit G proteins and arrestins,^23,24^ presumably via core engagement of G proteins and a “hanging” engagement of arrestins.^25^ It is noteworthy that PTH1R was among the first GPCRs for which arrestin proteins were shown to counterintuitively prolong G protein-mediated signalling .^24^

While the global conformation of PTH1R is similar in both the Gs and βarr-2 bound states, there are notable differences near the transducer binding pocket. TM5 shows an ∼3 Å shift in the arrestin vs Gs bound conformation (Figure 1F). This difference in TM5 might be due to insertion of the C-loop of βarr-2 in the space between TM3 and TM5. When the Gs- and βarr-2-bound structures are aligned, F245 within the C-loop clashes with the G protein-bound conformation of K388^5.64^ (Figure 1G), necessitating a conformational change in the base of TM5 of the PTH1R to accommodate the arrestin.

In the arrestin-bound state, helix-8 is very poorly resolved suggesting conformational heterogeneity. Despite the poorly resolved density, we determined that helix-8 principally adopts a conformation that is shifted ∼4 Å compared to the Gs-bound state (Figure 1H). We hypothesize that this difference is due to the lack of anchoring interactions of βarr-2 with helix 8 compared to the G protein-bound state where helix-8 engages with Gβ.^6,10^

We also observed modest alterations to the conformations of the peptide agonist and the orthosteric binding pocket in the βarr-2-bound PTH1R compared to the Gs-bound structure. The positioning of the C-terminus of SPT is shifted laterally by ∼3 Å (Figure 1D), and the N-terminal β^3^-alanine residue of SPT shows a slight (∼2 Å) shift downward in the βarr-2 bound state (Figure 1I). Concomitantly, nearby residues in TM5 and ECL3, W361^5.37^ and Y429, show rotameric changes (Figure 1I, 1J). Overall, the differences between the Gs and βarr-2 coupled states of SPT-bound PTH1R are more substantial than the differences among the Gs-coupled structures of PTH1R with a range of different peptide agonists, including when comparing SPT and PTH(1-34) bound structures.^5,6^

### The PTH1R ICL2 interface with βarr-2

The bottom of TM3 and ICL2 of PTH1R form an extensive and well-resolved hydrophobic interface with βarr-2, engaging a pocket formed by the βarr-2 finger loop, C-loop and Lariat loop (Figure 2A). To probe this interaction, we generated mutations in βarr-2 near the interface with PTH1R ICL2 (Figure 2B) and performed bioluminescence resonance energy transfer (BRET) assays in HEK293 cells to assess βarr-2 recruitment to the PTH1R (Figure 2C, S5A-B). Using SPT as an agonist, the mutations L74A and F76A in the βarr-2 finger loop, led to modest but significant reductions in maximal response (15% and 12%, respectively), with no detectable change in potency (Figure 2C, Table S2). In contrast, R66A, another finger loop residue mutation, had no impact on recruitment. Mutations to the C-loop residues F245A and Y250A both showed modest reductions (∼10%) in maximal response with no effect on potency (Figure 2C, Table S2). PTH(1-34) with these mutations showed qualitatively similar results to SPT, except for F245A, which did not show a statistically significant reduction in maximal response relative to WT PTH1R (Figure S6A, Table S2). Consistent with previous reports,^6,21^ SPT showed greater maximal βarr-2 recruitment compared to PTH(1-34), and this enhanced response of SPT was observed with all of the βarr-2 mutants examined (Figure S6C).

**Figure 2:**
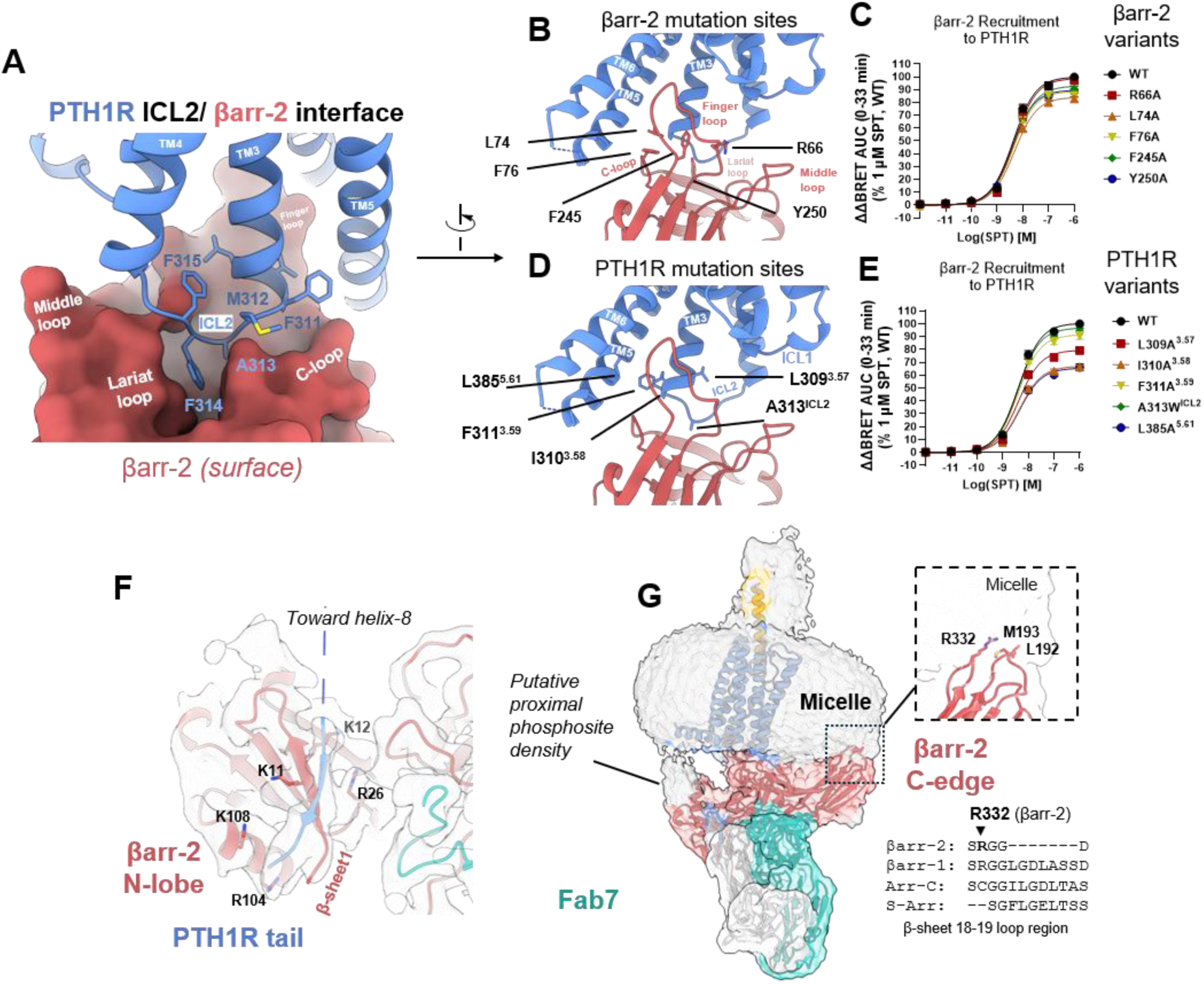
(A) The interface of PTH1R and βarr-2 near ICL2 with select features labelled. βarr-2 (in red) is shown in a surface representation. (B,D) Sites for mutagenesis in either βarr-2 (B) or PTH1R (D) are labelled with black lines. (C,E) Concentration-response plots of βarr-2-Venus recruitment to PTH1R-Nluc in HEK293A cells. Data were normalized with the response of 1 µM SPT representing 100%. Errors show standard error of the mean (SEM). (C) Recruitment of βarr-2 variants to wild-type PTH1R. N = 4. (E) Recruitment of wild type βarr-2 to variants of PTH1R. N = 5 in duplicate for all, except N = 4 in duplicate for F311A and A313W. (F) An image of the PTH1R tail interacting with βarr-2. Proximal basic residues of βarr-2 are shown as sticks and labelled. The translucent surface shows the cryo-EM map. (G) The PTH1R and βarr-2 model and map (rendered as a transparent silhouette at low threshold to show the micelle). The inset image shows a close up of the βarr-2 and select residues. The text shows canonical sequences for the four human arrestin proteins. -indicates a gap in the aligned sequence. Fig S7 shows additional detail for the putative proximal phosphosite.

Next, we generated complementary mutations in PTH1R near the ICL2/βarr-2 interface (Figure 2D, S5C-D, S6B). We selected three sequential sites near the bottom of TM3 for mutagenesis: L309A^3.57^, I310A^3.58^, and F311^3.59^ (superscripts indicate Wootten residue numbering^26^). Each of these mutants significantly reduced maximal βarr-2 recruitment induced by SPT, by 20%, 33%, and 8%, respectively, with no alterations to potency (Figure 2E, Table S3). We selected one proximal site on TM5, L385^5.61^, which showed a 34% reduction in maximal recruitment when mutated to alanine. The sidechain of A313^ICL^^2^ is buried in the pocket formed by βarr-2 residues including Y64, L130, I242, and Y250. We hypothesized that mutation of A313^ICL^^2^ to a bulky residue would sterically hinder βarr-2 engagement. The data did not support our hypothesis, and A313W^ICL^^2^ was indistinguishable from wild-type PTH1R. This lack of change could be due to compensatory interactions from the aromatic sidechain of A313W^ICL^^2^. Qualitatively similar effects were seen for PTH(1-34) with each of the mutants (Figure S6B, Table S3). Like the βarr-2 mutants, SPT showed significantly higher maximal responses for all of the receptor mutants compared to PTH(1-34), apart from L309A^3.57^ and I310A^3.58^ (Figure S6D), suggesting that L309A^3.57^ and I310A^3.58^ might have distinctive, ligand-dependant effects on arrestin recruitment with a role in the enhanced ability of SPT to couple the PTH1R to arrestin engagement.

In aggregate, the single mutants that we generated did relatively little to disrupt agonist mediated recruitment of βarr-2 to the PTH1R. This result is not particularly surprising given the structurally heterogeneous and multivalent nature of the arrestin interaction. Indeed, even ablation of the finger loop does not entirely abolish recruitment of arrestins to PTH1R.^14^

### Phosphopeptide tail and micelle interactions of βarr-2

Phosphorylation of the PTH1R C-terminal tail is an important determinant of arrestin coupling, as knockout of GRKs in cell lines greatly reduces PTH-induced arrestin recruitment.^14^ In our cryo-EM map, we observed density consistent with the PTH1R phosphopeptide tail interacting with the N-domain of βarr-2 (Figure 2F). This density was poorly resolved, suggesting heterogeneity. Nonetheless, we determined that parts of PTH1R’s C-terminal tail form an interface with the first beta-sheet of βarr-2, and we tentatively modelled the “distal” phosphosite cluster (Val500-Thr506) backbone into the density (Figure S7). Basic residues of βarr-2, including Lys11, Lys12, and Arg26, and Arg104, Lys108 that are proximal to, and likely interact with PTH1R phosphosites^27^, are illustrated in Figure 2F. This interface is consistent with cross-linking mass-spectrometry driven modelling of PTH1R and βarr-1,^28^ and the interface is similar to that of other receptors with arrestins.^29,30^ This phosphopeptide binding mode is not universal, however, as it contrasts with a crystal structure of βarr-2 bound to a phosphopeptide from the atypical chemokine receptor 3.^31^ At lower map thresholds, we observed density spanning from the micelle to the top of βarr-2’s N-domain (Figure 2G, S7). Due to its proximity with helix-8, we hypothesize that this spanning density corresponds to PTH1R’s C-terminus and might represent PTH1R’s proximal phosphosite cluster^14^ (Ser489-Ser495) transiently engaging with basic residues such as Lys158, Lys161, and Arg162 (Figure S7).

Among the human arrestin proteins, βarr-2 uniquely lacks C-edge loop residues (*e*.*g*. L334-S341 in βarr-1) that are thought to help anchor arrestins to membranes.^32–34^ In our reconstruction, we observed βarr-2 in a tilted position, with its C-edge angled up near the micelle, where residues including Leu192 and Met193 are positioned to interface with the micelle (Figure 2G). The sidechain of Arg332 projects toward the micelle boundary, possibly interacting with cholesteryl hemisuccinate or with negatively charged lipid headgroups in the context of a cellular membrane. Overall, our map suggests that the C-edge of βarr-2, despite lacking anchoring residues found in other arrestin paralogs, can likely still associate with membranes. This is consistent with single-molecule imaging experiments showing that βarr-2 can spontaneously associate with membranes, and a version of βarr-2 with mutations to the C-edge, including R332A, was defective in preassociation and lateral movement at the membrane.^35^

It is worth noting that PIP analogues can bind arrestins and have been detected in structures of other GPCRs bound to βarr-1.^36–38^ However, we did not observe obvious resolved density for the PIP2 analogue that we included in our cryo-EM sample. This lack of well-defined density correlating to PIP2 reflects observations that PTH1R can recruit arrestin mutants deficient in PIP binding,^39^ and that PIP3 may be more relevant than PIP2 for PTH1R-mediated arrestin recruitment.^40^

### Structural insights into PTH1R without a bound transducer

During initial 2D classification steps of our cryo-EM data, we observed particles containing Fab7-complexed βarr-2 with and without core receptor engagement (Figure 3A). The latter particles are consistent with arrestin in a “hanging” configuration, which is characterized by arrestin binding only to a receptor phosphopeptide tail.^25^ Despite accurate 2D alignments for these particles, insufficient numbers and orientations precluded 3D reconstruction of this “hanging” βarr-2 from our datasets. We were therefore unable to directly visualize PTH1R tail engagement, if present, with βarr-2 in these particles.

**Figure 3:**
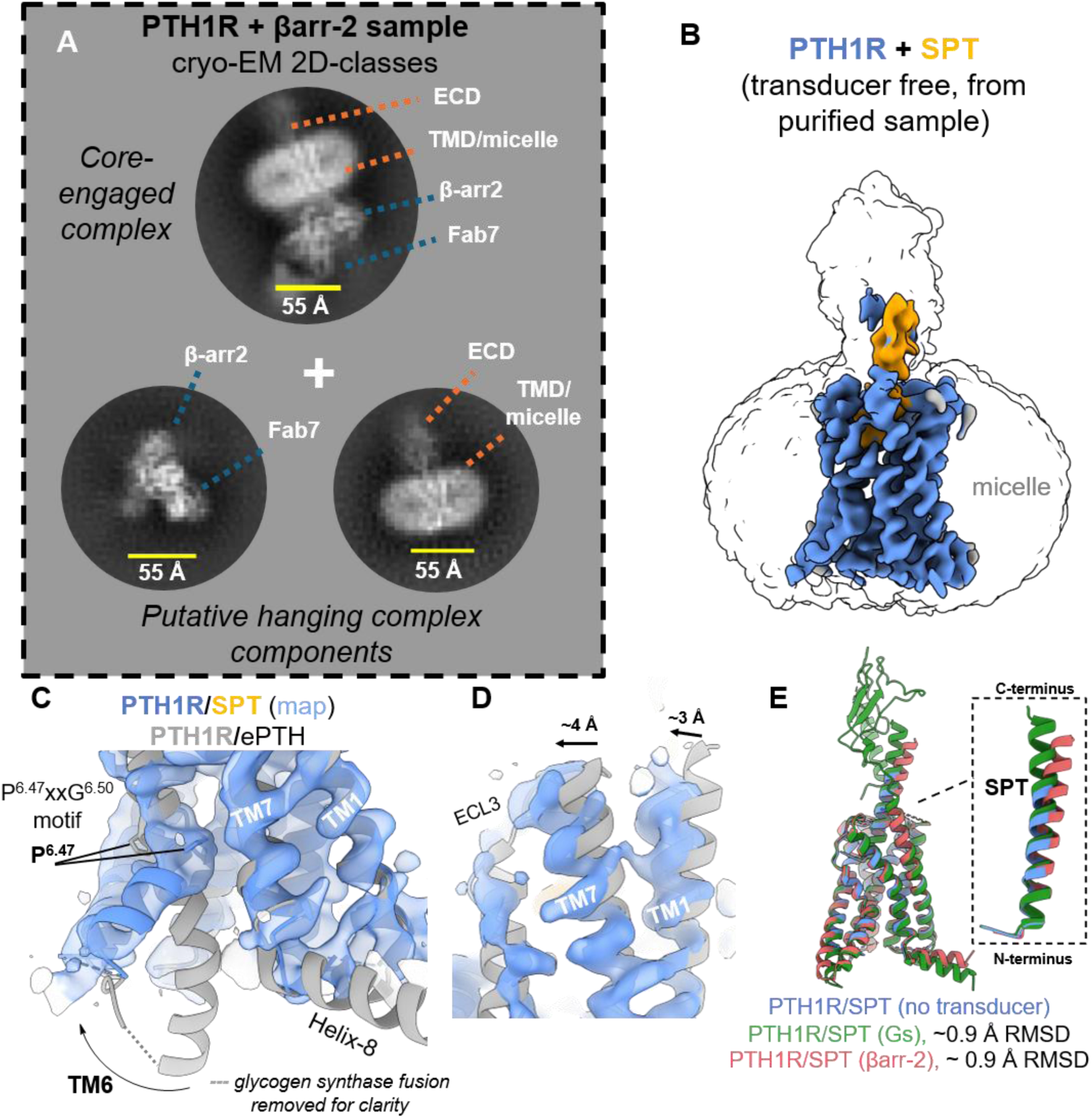
(A) PTH1R + β-arr2 complex components visualized by cryo-EM 2D-classification from a single sample. A core-engaged (above) and putative “hanging” PTH1R or β-arr2/Fab7 complex components (below). The yellow scale bars represent 55 Å. The 2D classes were generated from particles with box sizes that were binned from 300^2^ to 64^2^ pixels. The 2D classes of the core-engaged complex, arrestin+Fab7 complex, and receptor alone were generated with 25114, 76524, and 21217 particle projections, respectively. (B) A cryo-EM map of a transducer free SPT-bound PTH1R. (C,D) Alignment of an SPT-bound PTH1R (blue, with the cryo-EM map shown as a translucent blue surface) and the crystal structure of PTH1R bound to an agonist (gray, PDB: 6FJ3). (C) The arrow shows the relative displacement in the bottom of TM6. (D) The extracellular side of PTH1R. The distances in TM1 and TM7 were measured using C-alpha atoms from Glu182 and Trp437, respectively. (E) Alignments of the SPT-bound PTH1R in transducer free (blue), Gs (green, PDB: 25NV), and β-arr2 coupled states. The RMSD values indicate Cα RMSDs compared to the no transducer model. The inset image shows SPT alone from the same alignment.

We also observed complementary particles of detergent-solubilized PTH1R without βarr-2 and Fab7 (Figure 3A). GPCRs alone are typically too small for accurate cryo-EM particle alignment. However, we observed 2D-classes of PTH1R with surprisingly well-defined density for transmembrane helices and the extracellular domain. This data, combined with previous observations that the PTH1R ECD is highly flexible without an engaged peptide ligand,^5,7,41^ suggests that SPT can bind the TMD and stabilize the ECD of the receptor, even in the absence of an engaged transducer at the intracellular face of the TM domain. We questioned whether these ECD-stabilizing effects of SPT might enable transducer-free structure determination for PTH1R by cryo-EM. We have previously shown that a distinct SEC peaks, corresponding to transducer-free agonist-PTH1R complexes, could be recovered from preparations to form a complex of PTH1R and dominant negative form of Gαs (DNGs).^5^ We used this approach to access and image a sample of SPT-bound PTH1R (Figure S8).^6^

Due to the small size of the transducer-free PTH1R, we found that high-resolution *ab initio* refinement^42,43^ was necessary to generate an interpretable map (Figure 3B, S8, Table S1). We achieved an estimated resolution of ∼3.5 Å, though orientation analysis showed substantial directional resolution anisotropy. Nevertheless, we were able to model much of the PTH1R transmembrane domain, at least at the polypeptide backbone level. We excluded from modelling the receptor’s ECD, ECL1, helix 8, intracellular loops, as well as the C-terminal region of SPT, due to poor local resolution. Overall, the map is consistent with PTH1R in an active conformation (Figure 3C, 3D, 3E). Like in the G protein and arrestin bound PTH1R structures, SPT engages the orthosteric pocket primarily in a helical conformation. TM6 exhibits a hallmark, active-state kink near the PxxG motif (Figure 3C).^10^

The active conformation with SPT-bound PTH1R contrasts with previous structural and functional data with transducer-free class B1 GPCRs, which collectively pointed toward the hypothesis that agonists alone are insufficient to induce fully active receptor states. A crystal structure of PTH1R bound to an agonist showed an unkinked TM6 helix.^44^ A similar observation was made for the glucagon-like peptide-1 receptor,^45^ though the receptor constructs used for these two studies were modified to facilitate crystallization. The cryo-EM structure of transducer free CGRPR receptor bound to its cognate ligand primarily showed an inactive, unkinked TM6 conformation, with little agonist density in the TMD pocket.^46^ Biophysical measurements of the glucagon receptor indicated that an agonist alone is insufficient to fully induce the receptor’s active state.^47^ Our structure with SPT indicates that certain agonists can maintain an active-state in class B1 GPCRs, as assessed by the presence of a defined TM6 kink.

### Arrestins modulate ligand binding at PTH1R

To better understand how agonist binding and transducer engagement are allosterically coupled, we turned to BRET binding assays. We previously developed an assay system that uses nanoluc luciferase^48^ attached to the N-terminus of PTH1R (Nluc-PTH1R) and a fluorophore-labelled PTH(1-34) analogue (PTH-TMR).^49^ We expanded upon this system by genetically fusing transducer mimetics to the intracellular C-terminus of Nluc-PTH1R. A miniaturized version of Gs (mini-Gs)^50^, preactivated βarr-1, or preactivated βarr-2 was fused to the C-terminus of Nluc-PTH1R with a flexible linker (Figure 4A). Nluc-PTH1R and these fusions, designated Nluc-PTH1R-mGs, Nluc-PTH1R-βarr-1, and Nluc-PTH1R-βarr-2, were transiently expressed in HEK293 cells. We performed binding assays in a competition mode by using a fixed concentration of tracer (10 nM PTH-TMR) and a varying amount of unlabelled PTH or SPT. Assays were performed at low temperature (4°C) and with sodium azide poisoned cells to avoid confounding effects of receptor internalization. Using nanoluc luminescence as a readout, we found that fusion of mini-Gs to Nluc-PTH1R had no effect on total expression (Figure 4B, Table S4). In contrast, fusion of either preactivated βarr-1 or βarr-2 to Nluc-PTH1R reduced total expression by ∼50%, potentially reflecting the regulatory roles of arrestin.^51^

**Figure 4.**
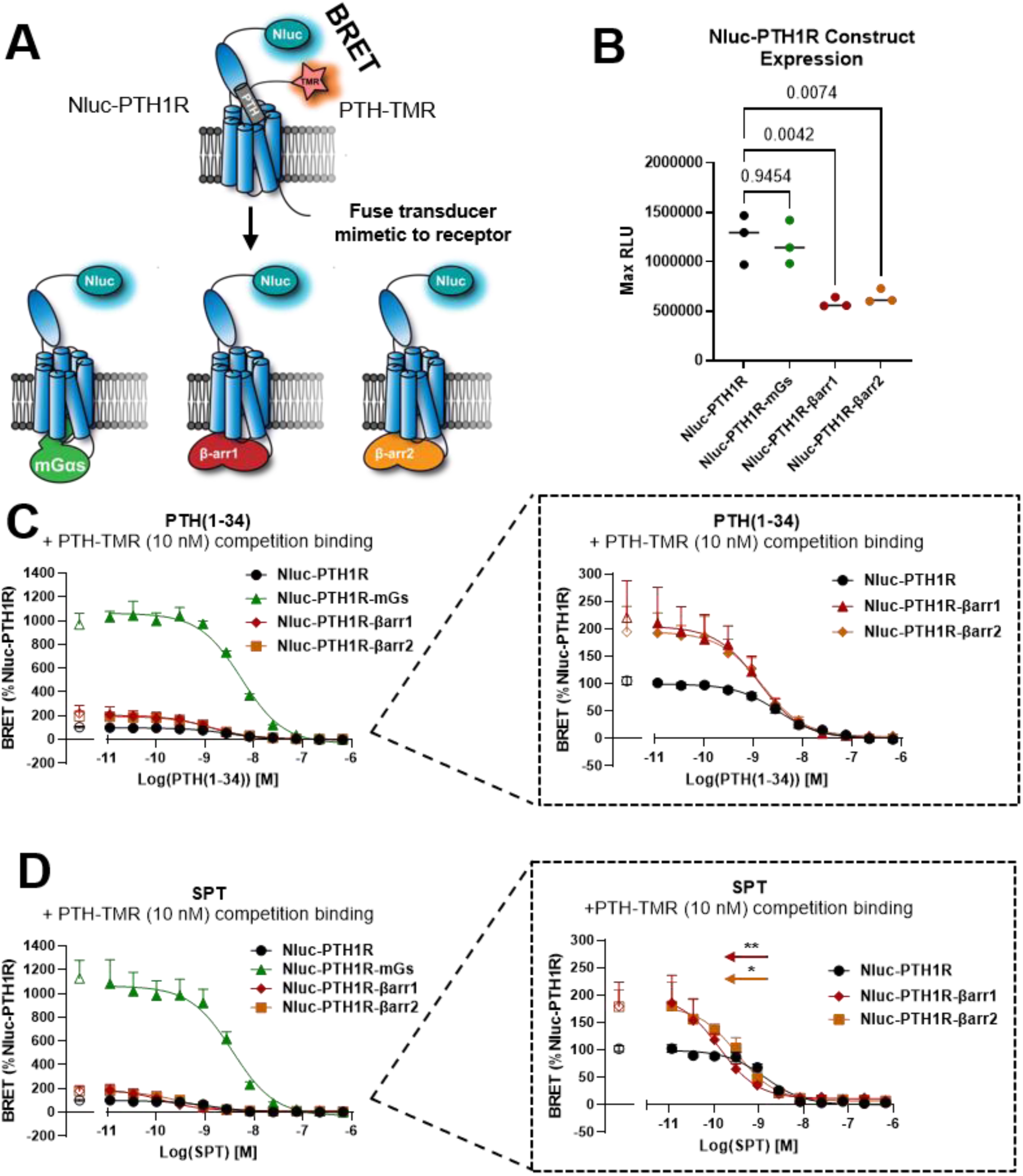
(A) A cartoon showing a BRET ligand binding assay for the PTH1R and expansion of the assay system by C-terminally fusing transducer mimetics to Nluc-PTH1R. The βarr1 and βarr2 mimetics were pre-activated by C-terminal truncation, and mGs represents mini-Gs. (B) Relative total expression of Nluc-PTH1R constructs as assessed by maximal luminescence. P values are shown above the lines. (C) Concentration-response BRET data using PTH-TMR (10 nM) and PTH(1-34) as a competitor. (D) Concentration-response BRET data using PTH-TMR (10 nM) and SPT as a competitor. ** P = 0.0022, * P = 0.0333 for *p*IC_50_ values of SPT at Nluc-PTH1R-βarr1 and Nluc-PTH1R-βarr2 compared to Nluc-PTH1R. All P values were determined using one-way ANOVA with Dunnett’s post-test. For concentration-response plots, the symbols without fill indicate the buffer response (*i.e.* no competitor ligand added), and the inset panels to the right shows the same data with a smaller y-axis range and without Nluc-PTH1R-mGs. n = 3 replicates performed in duplicate.

In the absence of unlabelled competitor peptides, BRET levels were 10-fold higher for Nluc-PTH1R-mGs compared to Nluc-PTH1R (Figure 4C, 4D, Table S4), suggesting that fusion of mini-Gs increases tracer affinity for PTH1R. This observation is consistent with reports that the presence of G proteins enhances agonist affinity.^52,53^ However, fusion of mini-Gs to Nluc-PTH1R did not significantly alter the *p*IC_50_ values for PTH(1-34) or SPT as unlabelled competitors (Table S4). Despite decreased expression, both arrestin-fused Nluc-PTH1R constructs showed increased BRET levels in the presence of the probe without competitor ligands compared to Nluc-PTH1R, suggesting that arrestins can also allosterically increase agonist affinity at PTH1R. Arrestin-mediated potentiation of agonist affinity has been observed with other GPCRs.^32,34,54^ The increase in BRET for the arrestin fusions was not as substantial as observed with the mini-Gs fusion (∼2-fold vs 10-fold, respectively), indicating that mini-Gs has a larger affinity-potentiating effect on PTH-TMR. For PTH(1-34), neither arrestin-fusion significantly affected the *p*IC_50_ values compared to Nluc-PTH1R. However, fusion of either βarr-1 or βarr-2 to Nluc-PTH1R significantly increased the *p*IC_50_ values of SPT (10-fold and 4-fold, respectively), indicating that SPT has selectivity for arrestin-associated PTH1R. These observations collectively suggest that the active state promoted by arrestin association is fundamentally distinct from the one promoted by G proteins.

## Discussion

Substantial efforts have focused on understanding the distinct binding affinities that peptides have for different conformational states of PTH1R.^2,55–57^ The native hormones fragments, PTH(1-34) and PTHrP(1-36), as well as the drug abaloparatide, have similar affinities for the PTH1R G protein-associated state (denoted R^G^) but differing affinities for the G protein free state (denoted R^0^).^55^ These selectivities are hypothesized to underpin some of the different physiological and therapeutic activities of these agonists.^58–60^ We anticipate that our Nluc-PTH1R-mGs construct might serve as a useful, consolidated tool for assessing R^G^ affinity. Moreover, our competition binding data using arrestin-fused Nluc-PTH1R constructs and SPT support the existence an additional state, R^A^ (the arrestin associated PTH1R conformation), that is distinct from both the R^G^ and R^0^ states. The existence of an R^A^ state might not be unique to PTH1R, as arrestin-mediated alterations to the relative affinities of agonists have been observed for the glucagon-like peptide-1 receptor (GLP1R), a related class B1 GPCR.^61^ Comparisons of our cryo-EM structures including SPT bound βarr-2 and Gs^6^ also support the presence of conformational differences between R^A^ and R^G^ states, which might underlie SPT’s selectivity in binding assays. In turn, this transducer preference might translate into the unique intracellular trafficking behavior that SPT exhibits, including diminished trafficking to recycling endosomes.^6^

Using SPT, we were able to generate a cryo-EM reconstruction of a transducer free PTH1R following separation from the DNGs transducer bound species, which revealed the receptor in an active conformation with the peptide N-terminus engaged in the TMD. We posit that the ability of SPT to stably engage with the TMD of the PTH1R without a transducer reflects its high potency for activating an ECD-truncated version of the receptor.^21^ Because SPT showed a relative preference for binding arrestin-fused Nluc-PTH1R constructs, we initially hypothesized that we might be able to detect conformational signatures of the βarr-2 bound-state (*e.g.* more outward distal TM5 positioning, Figure 1F) in the transducer-free structure. However, we could not detect these signatures from our data. We attribute this, at least partially, to the very low resolutions in the distal regions of the TMs, as well as the modest differences between the Gs and βarr-2 bound-states. A noteworthy caveat of our transducer-free SPT+PTH1R structure is that the map was generated from a small subset (∼2%) of the particles that were initially picked from micrographs. These selected particles were included based on their ability to align well during image classification steps. Moreover, the SPT-bound receptor was purified from a sample that contained Gs protein, which might have influenced the receptor’s conformation. It is therefore possible that the conformation that we observed in the final reconstruction does not represent the average behavior of SPT-bound PTH1R but still highlights that some SPT bound receptors can adopt or maintain a fully active conformation in the absence of a bound transducer.

Our cryo-EM structure with a GRK5-treated PTH1R sample suggests that there is heterogeneity in the way that this phosphorylated C-terminus engages βarr-2. This observation is perhaps unsurprising for several reasons. Firstly, chemical heterogeneity of post-translational modifications in the receptor’s C-terminus is likely permitted by the preactivated arrestin that we used, since these arrestin constructs do not necessarily require receptor phosphorylation to form a complex.^62^ Also, more than ten phosphosites in PTH1R’s C-tail have been identified,^14,63^ and all these phosphorylated residues might be competent to bind different basic sites on βarr-2. Finally, it is worth noting that nearly all cryo-EM structures of arrestin-bound GPCRs have included the antibody fragment, Fab30 (or its single-chain derivative, ScFv30).^30,32,36,64–67^ When bound to arrestins, these antibody fragments directly interact with co-bound phosphopeptides, which might enrich certain modifications or conformations. In contrast, Fab7, which we used for our structure, does not interact as directly with phosphopeptides,^22^ and therefore Fab7 might allow for increased phosphopeptide heterogeneity compared to Fab30. Further studies will be required to elucidate the molecular level interactions of PTH1R phosphopeptides with βarr-2.

## Conclusion

Here, we used SPT to determine the molecular basis for core-engagement of βarr-2 with PTH1R. We found that 3D-classification steps were important for producing an interpretable structure, due to flexibility between βarr-2 and PTH1R. In our well-resolved cryo-EM map, we observed outward movement of TM5 relative to the Gs-coupled PTH1R structure bound with the same peptide agonist.^6^ This observation aligns with previous computational studies showing that two PTH1R agonists, which have different capacities to recruit arrestins, induce different TM5 conformations.^68^ Our structure with βarr-2 complements recently disclosed structures of PTH1R bound to βarr-1,^69,70^ all of which contrast with the structure of the another class B1 GPCR, the chimeric glucagon receptor (GCGR) with a vasopressin receptor (V2) C-terminus, in an inactive state and a “tail-engaged” configuration with βarr-1.^36^ It remains to be seen whether GCGR can adopt a core-engaged conformation with arrestins as PTH1R does, whether arrestins can tail-engage with PTH1R as seen in the reported GCGR structure, and whether these different binding modes mediate distinct functional outcomes.

There are very limited examples of structures of GPCRs engaged with βarr-2^22,71^ potentially due to a lack of tools for stabilizing βarr-2. For instance, the antibody fragment Fab30, which has been widely used for studying βarr-1-containing complexes, fails to recognize the vasopressin 2 receptor-bound βarr-2 conformation.^16^ We have shown that Fab7 can form a stable, well-resolved receptor-βarr-2 complex with PTH1R, supporting the hypothesis that Fab7 might be useful for examining other GPCR-βarr-2 complexes.^22^

Our binding data showed that, unlike PTH(1-34), SPT has higher affinity for the arrestin-fused versions of Nluc-PTH1R, supporting the existence of an arrestin-coupled receptor state (R^A^), distinct from the G protein-coupled (R^G^) and transducer free states (R^0^).^58^ Since these affinity measurements can probe allostery between an agonist with different transducer proteins, we hypothesize that comparisons of R^G^ and R^A^ affinities could aid in identifying and characterizing biased agonists, ones that tune signalling through multiple pathways at a single receptor.^72^

Overall, our findings help to elucidate the structural basis for arrestin recruitment by the PTH1R and our functional data illuminates routes for the development of advanced therapeutics targeting class B1 receptors.

## Methods

### Insect cell culture

*Spodoptera frugiperda* (Sf9) cells were cultured in an orbital shaking incubator at 27°C using ESF 921 Insect Cell Culture Medium (Expression Systems). Recombinant baculovirus was generated using the Bac-to-Bac expression system (ThermoFisher Scientific). To generate cell pellets, Sf9 cells (3 million cells/mL) were infected with baculoviruses, harvested by centrifugation after ∼48 h of shaking at 27 °C, and stored at -80 °C.

### Mammalian cell culture

HEK293A cells were maintained in a 5% CO_2_ atmosphere at 37 °C in 175 cm^2^ culture flasks in DMEM with 5% FBS.

### Construct design

C-terminally truncated (“pre-activated”) human β-arrestin-2 (residues 1-379) was inserted into a pET15b vector. A sequence encoding HiBit peptide (VSGWRLFKKIS) was included immediately after the start codon, followed by an 8-amino acid linker sequence (GSSGSSGG). A His6 tag was included immediately before the stop codon, preceded by an 8-amino acid linker sequence (GSSGSSGG). The HA-FLAG-3C-PTH1R-3C-Lgbit (PTH1R-Lgbit) construct was generated a pFastbac Dual vector from HA-FLAG-3C-PTH1R-3C-His.^5^ Following the C-terminus of human PTH1R, a 3C-cleavage site, 15-amino acid linker (GGSGGGGSGGSSSGG) and Lgbit were fused in frame. For the GRK5-3C-His construct, GRK5 (*Bos taurus,* residues 1-561) was inserted into a pFastbac Dual vector with a modified 3C-cleavage site (VDLEVLFQGP) followed by a His6 tag at the C-terminus. β-arrestin-2-Venus was generated in a pcDNA3.1 vector with a seven amino acid linker (WRPHGST) between the C-terminus of β-arrestin-2 and the N-terminus of Venus. PTH1R-Nluc was generated in a pcDNA3.1 vector by fusing nanoluc, without its N-terminal methionine, to the C-terminus of PTH1R following a 14 amino acid linker (GGSSSSGGSSSSGG). PTH1R-Nluc included a cmyc tag (EQKLISEEDL) inserted between Ala28 and Asp29. Mutants of β-arrestin-2-Venus and PTH1R-Nluc were generated by site-directed mutagenesis using custom oligonucleotide primers (IDT) and Q5 High-Fidelity 2X Master Mix (New England Biolabs), according to the manufacturer’s instructions. Nluc-PTH1R-transducer fusion constructs were generated in pcDNA3.1 vectors using Nluc-PTH1R^49^ (Addgene: 162577) as a template sequence. Either mini-Gs (construct 393),^50^ βarr1_(2-382)_, or βarr2_(2-379)_ was fused in frame to the C-terminus of Nluc-PTH1R following a 16 amino acid linker (GSSGSSGSSGSSGSSG).

### β-arr2 preparation

Chemically competent NiCo(DE3) *E*. *Coli*. were transformed with a pET15b vector encoding Hibit-β-arrestin-2-(ΔCT)-His and selected with LB-agar plates containing carbenicillin. Terrific broth containing carbenicillin (4 L) was inoculated with the transformed bacteria and grown at 37 °C with orbital shaking (200 rpm) to an optical density (OD_600 nm_) of ∼1. The culture was then cooled on ice with occasional shaking for 25 min, after which isopropyl β-d-1-thiogalactopyranoside (IPTG) was added to a final concentration of 25 µM. The culture was incubated overnight at 16 °C with orbital shaking. The culture was centrifuged at 3000 *g* for 15 min at 4 °C, and the supernatant was discarded. The pellet was resuspended in 150 mL of ice-cold lysis buffer (50 mM HEPES pH 7.4, 500 mM NaCl, 15% glycerol, 5 µM β-mercaptoethanol + 15 mg lysozyme, 1 µL benzonase and 2 mini EDTA free protease inhibitor tablets) and stirred for 20 min at 4 °C. The mixture was dounce homogenized before high-pressure homogenization using an Avestin Emulsiflex C3 (15k psi, two passes). The mixture was kept on ice before and after homogenization, and the homogenizer’s outlet line was cooled on ice. The homogenized mixture was centrifuged at 8100*g* for 20 min at 4 °C, and the supernatant was passed through a glass-fiber prefilter. Imidazole was added to the filtrate to a final concentration of 2 mM, followed by 1 mL of Talon superflow resin. Batch binding was performed with gentle agitation for 2 h at 4 °C. The resin was then loaded into a fritted glass column and washed with 125 mL of ice-cold wash buffer (20 mM HEPES pH 7.4, 500 mM NaCl, 10% glycerol, 5 mM imidazole, and 5 µM β-mercaptoethanol). Protein was eluted from the resin with 10 mL of ice-cold elution buffer (20 mM HEPES, 500 mM NaCl, 150 mM imidazole, 10% glycerol, 5 µM β-mercaptoethanol, pH 7.5). The protein was concentrated using a 30 kDa MWCO centrifugal concentrator to ∼2.7 mg/mL, flash frozen with liquid nitrogen, and stored at -80 °C.

### Fab7 preparation

Chemically competent BL21(DE3) *E. Coli.* were transformed with a plasmid encoding Fab7^22^ heavy and light chains and selected with carbenicillin-containing Luria–Bertani(LB)/agar plates. Six liters of LB medium with carbenicillin (100 µg/mL) was inoculated with the transformed bacteria and grown at 37°C with orbital shaking to an optical density (OD_600 nm_) of 0.6-0.7. The culture was then cooled on ice for 15 min, and IPTG was added to a final concentration of 500 µM. After orbital shaking overnight at room temperature, the culture was centrifuged at 4500 *g* for 15 min at 4°C. The supernatant was discarded, and the cell pellet was stored at -80°C. To isolate Fab7, the cell pellet was thawed and resuspended in 100 mL of lysis buffer (50 mM HEPES, pH 8, 300 mM NaCl, 2 mM CaCl_2_ + 2 µL benzonase, 7 mg lysozyme, and two mini EDTA protease inhibitor tablets). The mixture was dounce homogenized before high-pressure homogenization with an Avestin Emulsiflex C3 (three passes at ∼15k psi). The resulting mixture was heated to 63°C for 25 min. The heat-treated mixture was centrifuged at 8100 *g* for 15 min at 4°C, and the supernatant was passed through a glass fiber prefilter. Protein L resin (∼5 mL) was equilibrated with buffer (20 mM HEPES, 125 mM NaCl, 5 mM MgCl_2_, pH 7.4) and added to the filtrate. After 1.5h of batch binding at room temperature, the resin was loaded into a column with a fritted glass filter and washed with 150 mL of ice-cold wash buffer (50 mM HEPES, 300 mM NaCl, pH 8). Fab7 was eluted from the resin with ice cold elution buffer (100 mM glycine, pH 2.7, adjusted with conc. HCl). During the elution process, 0.5 mL of HEPES (1 M, pH 7.4, ice-cold) was added to the elution mixture for every 5 mL of eluate from the column. In total, 21 mL was eluted from the resin, and this solution was diluted with 9 mL of exchange buffer (20 mM HEPES, 100 mM NaCl, pH 7.4). Using a 30 kDa MWCO centrifugal concentrator unit, Fab7 was concentrated to 1 mg/mL, and the buffer was exchanged (into 20 mM HEPES, 100 mM NaCl, pH 7.4) until ∼20 mM glycine remained in the solution. Aliquots of Fab7 were flash frozen in liquid nitrogen and stored at -80°C.

### SDS-PAGE and western blotting

For western blotting of whole Sf9 cell lysates, samples were prepared by centrifugation of a 1 mL sample of cell suspension at 8000 *g* for 2 min. The pellet was resuspended in 250 µL of buffer (20 mM HEPES, 100 mM NaCl, 2 mM MgCl_2_ supplemented with benzonase). SDS-PAGE samples were mixed in a 1:1:1 ratio (by volume) of sample, 10% SDS (%w/v in H_2_O), and Laemmli sample buffer (with or without 2-mercaptoethanol). This mixture was loaded onto a gel (10 µL/well, 4-15% TGX gel, Biorad), and proteins were separated by SDS-PAGE at 200V for 30 min. Gels were stained using InstantBlue Coomasie stain (Abcam). For western blotting, proteins were electroblotted onto a PVDF membrane at 20V for 12h at 4°C and blocked with 5% BSA. Proteins were probed with either mouse M1 anti-FLAG antibody (1 µg/mL, Merck) or mouse anti-Penta-His antibody (0.5 µg/mL, Qiagen), and primary antibodies were detected using IRDye680 Goat anti-mouse IgG antibody (0.2 µg/mL, LiCORbio). Western blots were imaged using a GE Typhoon 5.

### PTH1R + βArr2 complex purification

An Sf9 insect cell pellet (6.1 g, from 0.5 L of culture) expressing PTH1R-Lgbit and GRK5-3C-His was thawed and resuspended in 30 mL of buffer (20 mM HEPES, 125 mM NaCl, 5 mM MgCl2, pH 7.4). To the mixture was added one mini EDTA-free protease inhibitor tablet, 1 µL benzonase, 1 µM peptide SPT, and 1 mM ATP. The mixture was dounce homogenized with a tight pestle and stirred at room temperature for 10 min before the addition of 1 µM diC8PI(4,5)P2 (Echelon Biosciences cat# P-4508, from a 4.66 mM stock in water). After another 10 min of stirring at room temperature, sodium orthovanadate (from a 50 mM stock in water) was added to a concentration of 2 mM. After another 5 min of stirring at room temperature, Hibit-β-arrestin-2-(ΔCT)-His (330 µg) was added to the mixture. Following another 30 min of stirring at room temperature, the mixture was centrifuged at 8500 *g* for 14 min at 4°C. The supernatant was discarded, and the pellet was resuspended in 40 mL buffer (20 mM HEPES, 125 mM NaCl, 5 mM MgCl2, 5 mM CaCl2 pH 7.4). To this mixture was added 3 µM diC8PI(4,5)P2, 1 µM SPT peptide, 800 µg Hibit-β-arrestin-2-(ΔCT)-His, 1 mg Fab7, 10 mL detergent solution (5% LMNG + 1% CHS in H_2_O), and sodium chloride (250 µL, 5 M NaCl). The mixture was stirred at 4°C for 1h and then centrifuged at 8500g for 30 min at 4°C. The supernatant was passed through a glass fiber prefilter, and M1 anti-FLAG resin (∼4 mL) was added to the filtrate. After batch binding at 4 °C with gentle agitation for 2h, the resin was loaded into a fritted glass column and washed with 150 mL of ice-cold wash buffer (20 mM HEPES pH 7.4, 125 mM NaCl, 5 mM MgCl_2_, 5 mM CaCl_2_, 1 µM diC8PI(4,5)P2, 1 µM SPT, 0.01% LMNG, 0.002% CHS). Protein was eluted from the resin with 15 mL of ice-cold elution buffer (20 mM HEPES pH 7.4, 125 mM NaCl, 5 mM MgCl_2_, 10 mM EGTA, 20 µM diC8PI(4,5)P2, 1 µM SPT, 0.31 mg/mL FLAG peptide, 0.01% LMNG, 0.002% CHS). TCEP (to 0.1 mM final from a 0.5 M stock) and 300 µg Fab7 were added to the elution and mixed thoroughly. The mixture was concentrated to 500 µL using a 100 kDA MWCO centrifugal filter (at 3200 g for 2 min intervals with mixing in between). The concentrate was spin-filtered (0.22 µm) and injected onto a Biorad system equipped with a GE Superdex 200 Increase 10/300 GL size-exclusion chromatography (SEC) column, BioFrac Fraction Collector, and a Shimadzu RF10AXL Fluorescence detector. The complex was resolved with a 0.5 mL/min flow of buffer (20 mM HEPES pH 7.4, 125 mM NaCl, 5 mM MgCl_2_, 2 µM SPT, 0.1 mM TCEP, 1 µM diC8PI(4,5)P2, 0.00075% LMNG, 0.0002% CHS, 0.00024% GDN). Fractions containing complex were pooled and concentrated to 4.9 mg/mL using a 100 kDa MWCO centrifugal concentrator unit. One of the two cryo-EM grids used for analysis was prepared immediately, and the other grid was prepared following flash-freezing of the sample with storage at -80°C. Freeze-thawing did not substantially affect the sample homogeneity, as assessed by chromatographic analysis of purified sample using the same SEC conditions described above.

### SPT + PTH1R preparation

Preparation of the SPT bound PTH1R sample was described in Kim *et al*.^6^ In brief, transducer-free PTH1R was separated from Gs heterotrimer-complexed PTH1R using size-exclusion chromatography (elution time of ∼23 min vs ∼21 min for Gs-complexed and transducer-free, respectively) and concentrated to 2.6 mg/mL using a 50 kDA MWCO centrifugal concentrator unit. The concentrated sample was kept on ice for ∼1h before cryo-EM grids were prepared.

### Cryo-EM grid preparation

Cryo-EM grids containing were prepared using liquid ethane and a Vitrobot MkIV (ThermoScientific) operated at 4 °C. Grids (Quantifoil r1.2/1.3, Au-coated^73^) were glow discharged for 60 s using a GloQube Plus (20 mA, negative polarity, air chamber, Quorum Technologies).

For the cryo-EM grids containing SPT/PTH1R/β-arrestin-2, the Vitrobot was operated at 100% humidity. For the first grid (prepared without freeze-thawing the sample, corresponding to dataset 1), a volume of sample (3 µL) was pipetted onto the grid, and blot force 20 and a blot time of 4s were used before plunge freezing. For the second grid (prepared after freeze-thawing the sample, corresponding to dataset 2), blot force 22 and a blot time of 3 s were used.

For the cryo-EM grid containing isolated SPT/PTH1R, the Vitrobot was operated at 97% humidity. Grids were prepared on the same day as protein purification (*i.e.* without freeze-thawing). A volume of sample (3 µL, 2.6 mg/mL) was pipetted onto a grid, and blot force 20 and a blot time of 6 s were used before plunge freezing.

### Cryo-EM data acquisition

Cryo-EM data for the SPT/PTH1R/βArr2 sample was acquired using a ThermoScientific Glacios transmission electron microscope outfitted with a Falcon 4i camera. The microscope was operated at 200 kV in nanoprobe mode with 50 µm C2 and 100 µm objective apertures inserted. An indicated magnification of 120,000x was used, resulting in a pixel size of 0.86 Å. Movies were collected as compressed tiff files from two separate sessions using two grids (see description above). EPU 3.9.1.8206 software was used to automate data collection. For the first grid (dataset 1, prepared without freeze-thawing), 12481 movies, with 44 fractions each, were collected with dose of 50 e^-^/A^2^ applied over 5.1 s. For the second grid (dataset 2, prepared after freeze-thawing the sample), 16569 movies, with 44 fractions each, were collected with a dose of 50 e^-^/A^2^ applied over 6.44s. The requested defocus ranges were -1 to 1.8 µm and -0.7 to -1.7 µm for datasets 1 and 2, respectively.

Cryo-EM data for the SPT/PTH1R sample was acquired using a Titan Krios G1 outfitted with a Gatan K3 camera and Gatan GIF Quantum energy filter. Images were recorded with an indicated magnification of 130,000 x resulting in a pixel size of 0.65 Å. A dose of 60e^-^/Å^2^ was applied over 3.41 s. The camera was operated in correlated double sampling (CDS) mode, and 6056 movies were saved as TIFF files with 60 subframes.

## Data processing

Detailed schemes for the cryo-EM data processing can be found in figures S2 and S3. For the cryo-EM data of PTH1R and βArr2, two datasets with 12481 micrographs and 16569 micrographs (referred to as dataset 1 and dataset 2, where relevant) were processed independently, and selected particles were combined after reference-based motion correction. Patch motion correction and patch contrast-transfer function (CTF) estimation were performed using CryoSPARC 4.6.0.^42^ Micrographs were excluded on based on resolution, astigmatism, and total motion criteria. The micrographs were denoised using the CryoSPARC 4.6.0 pretrained model. Low resolution (20 Å lowpass filtered) templates, generated from a preliminary map of the PTH1R-βArr2 complex reconstructed from particles picked with the blob picker, were used to pick particles on denoised micrographs. Particles were extracted with either a box size of 288 px or 300 px (Fourier cropped to 64 px). Multiple rounds of 2D-classification were performed using CryoSPARC 4.6.0. For some steps, two rounds of 2D-classification were performed in parallel using different random number generator seeds, and the union of the selected particles sets was carried forward. Non-uniform refinement and reference-based motion corrected were performed with particles with box sizes of 320 px. A final 2D-classification step was performed before particles from the two datasets were combined, and non-uniform refinement was performed using CryoSPARC 4.6.0 to generate a consensus reconstruction (918230 particles, 3.10 Å). To generate the 3D classes shown in Figure 1A and S3, local refinement with a focussed mask on Fab7 and βArr2 was performed, with subsequent 3D-classification focused on the receptor. The well-resolved maps that were used to generate a composite map that was used for atomic modelling was generated by first performing 3D-classification on the consensus refinement. The most well-resolved class was subjected to non-uniform refinement. Local refinement with a focus mask on Fab7 and βArr2 was used to generate one of the component maps (266986 particles, 2.98 Å). Further 3D-classification following the non-uniform refinement step was performed. The most well resolved class was subjected to non-uniform refinement, providing the other component map (3.35 Å, 100740 particles). A composite map was generated from the two component maps using Phenix 2.0.5936.

For the dataset of PTH1R+SPT, 6056 micrographs were motion corrected using MotionCorr2,^74^ and CTF estimation was performed using CTFFIND 4.1.14.^75^ Micrographs with estimated resolution values above 5 Å were excluded from further processing. CrYOLO 1.7.6^76^ was used to perform particle picking, and 4100647 particle projections were extracted with a box size of 288 px (binned to 64 px). 2D-classification was performed using CryoSPARC 4.1.2. Selected particles were re-extracted with a box size of 288 and multiple rounds of 2D-classification were performed with the maximal resolution option set to 4 Å. Homogenous *ab initio* refinement, performed using CryoSPARC 5.0.1, was used to simultaneously generate an initial map and perform a gold-standard particle split refinement.

Local refinement, with a map excluding the micelle, was used to generate the final consensus map from 79722 particles (3.45 Å, 0.143 FSC threshold). Map local resolution estimates were generated using either cryoSPARC 4.6.0 or Phenix 2.0-5936.^77^

### Atomic modelling

Alphafold-multimer^78^ was used to generate initial models of Fab7 heavy and light chains and βArr2 (separately from Fab7). The structure of PTHrP(1-36) and PTH1R bound to Gs (PDB: 8FLR)^5^ was used as an initial model for PTH1R and SPT. ISOLDE,^79^ implemented in ChimeraX 1.10.1,^80^ was used to perform initial flexible fitting. Link files for unnatural residues were generated using JLigand, as implemented in CCP4i version 7.1.017.^81^ Manual refinement was performed using Coot 0.9.6,^82^ and real-space refinement and validation were performed using Phenix 1.19.2.^77^

### Arrestin recruitment assays

Near confluence, HEK293A cells were washed with PBS and harvested with EDTA (0.196 g/L in PBS). Cells were pelleted at 350 *g* for 3 min, resuspended in 6 mL of DMEM with 5% FBS, and counted using a Countess 3 automated cell counter. The cells were diluted to 0.165 M cells/mL in DMEM with 5% FBS, and 5 mL of this suspension was added to a well of a 6-well plate for each transfection condition. A transfection mixture (0.5 mL, see below for preparation) was added to the 5 mL cell suspension and the suspension was gently mixed orbitally for ∼10 s. The cells from each transfection condition were pipetted into two columns of a clear-bottom, white walled 96-well assay plate (100 µL/well). The 96-well plate was placed in a humidified incubator with a 5% CO_2_ atmosphere at 37 °C.

Transfection mixtures were prepared by adding 275 ng of PTH1R-Nluc (or a mutant thereof, where relevant) plasmid DNA and 1094 ng of βarr2-Venus (or a mutant thereof, where relevant) to 250 µL of sterile-filtered 150 mM NaCl in water. Stocks of plasmid DNA were prepared in endotoxin-free TE buffer by HiSpeed Maxiprep according to the manufacturer’s instructions (Qiagen). Separate solutions containing transfection reagent were prepared by adding PEI MAX (19.8 µL, 1 mg/mL, pH 7 in water) to sterile filtered 150 mM NaCl in water (500 µL). After ∼10 minutes, 250 µL of the PEI-containing mixture was gently mixed and pipetted into each 250 µL DNA mixture. These transfection mixtures were prepared ∼15 min before addition to cell suspensions.

Approximately 48 h after transfection, the 96-well plate was removed from the incubator, and the medium was removed by aspiration and replaced with assay buffer (1 X HBSS + 0.1% BSA + 20 mM HEPES (pH 7.4), 80 µL/well). The plate was moved to an incubator (37 °C) for five min. H-coelenterazine was then added (10 µL per well of 50 µM h-coelenterazine in assay buffer prepared from a 5 mM h-coelenterazine stock in ethanol), and the plate was kept at 37 °C for four min.

The plate was then read using a BMG Pherastar FS plate reader set to 37 °C using simultaneous dual emission measurements (optical filters: 535 nm, 30 nm bandpass and 475 nm, 30 nm bandpass). The detectors’ gain settings were first adjusted using the middle two columns (columns 6 and 7), and three basal measurement cycles were performed (full plate, 120 s/cycle).

The plate was ejected and peptide solutions (diluted in assay buffer from 1 mM stocks) were added to the plate (10 µL/well). Another 17 cycles were measured following peptide addition.

Experiments were conducted independently with either n = 4 or 5 with duplicate replicates. Data were analyzed using a combination of BMG Labtech MARS 3.32, Graphpad Prism 10.6.1, and Microsoft Excel (version 2602). Timepoints were translated to define the first measurement following peptide addition as 1 min. BRET values were generated by taking the ratio of the two channel measurements (I_535nm_/I_475nm_). ΔΔBRET values were calculated by performing serial baseline subtraction using the buffer treated wells and using the mean of the three basal measurements. Area under the curve (AUC) calculations were performed on the ΔΔBRET time courses, the AUC values were normalized with 100% representing the response of 1 µM of either SPT or PTH(1-34), and the resulting values were grouped to generate concentration-response plots. For the concentration-response plots comparing SPT and PTH(1-34), the AUC values were grouped without normalization. The concentration-response data were fit to three parameter sigmoidal curves with baselines constrained to zero. Errors for fitted parameters were estimated by calculating symmetrical asymptotic approximate standard errors using Graphpad Prism 10.6. Basal BRET values were calculated by averaging BRET values prior to peptide addition. Relative receptor expression was estimated by averaging I_475nm_ values prior to peptide addition.

### BRET binding assays

HEK293A cells were harvested, transfected, and added to 96-well plates in a nearly identical manner as arrestin recruitment assays (see above). However, transfection mixtures were instead prepared by first adding 1650 ng of plasmid (pcDNA3.1) DNA encoding either Nluc-PTH1R, Nluc-PTH1R-mGs, Nluc-PTH1R-βArr1(ΔCT), or Nluc-PTH1R-βArr2(ΔCT) to 250 µL of 150 mM NaCl in water. Separate solutions containing transfection reagent were prepared by adding PEI MAX (13.2 µL, 1 mg/mL, pH 7 in water) to sterile filtered 150 mM NaCl in water (500 µL). After ∼10 minutes, the PEI-containing solution was gently mixed and 250 µL was pipetted into each 250 µL DNA mixture. These transfection mixtures were prepared ∼15 min before addition to cell suspensions. Transfection mixtures (0.5 mL) were added to suspensions of cells (5 mL, 0.165 M cells/mL, as above), gently mixed, and 100 µL/well of this mixture was added to two rows of a white-walled, clear bottom 96 well plate. The plate was placed in a humidified incubator at 37 °C with a 5% CO_2_ atmosphere.

Approximately 48 h after transfection, the media was aspirated and replaced with 90 µL/well of assay buffer (1 X HBSS + 0.1% BSA + 20 mM HEPES (pH 7.4)) supplemented with 0.05% (w/v) sodium azide. The plate was then refrigerated (4 °C) for 20-30 min before peptide addition. Competitor peptide solutions (prepared in assay buffer supplemented with 100 nM PTH(1-34)-35K^TMR^)^49^ were added to the plate (10 µL/well). The plate was wrapped in aluminium foil and placed in a refrigerator (4 °C). After ∼18 h, a solution of H-coelenterazine (50 µM from a 5 mM stock in ethanol) was prepared in assay buffer. This solution of H-coelenterazine was added to the plate (10 µL/well), and the plate was transferred to a BMG Pherastar FS plate reader equipped with two optical filters (460 nm, 80 nm bandpass and 610 nm, longpass) set to 25 °C. After four minutes, the gain was adjusted for both channels using the middle two columns (6 and 7). The plate was read over 20 kinetic cycles using simultaneous dual emission measurements with a kinetic cycle time of 121 seconds.

Experiments were conducted with n = 3 independent experiments conducted in duplicate. Data were analyzed using a combination of BMG Labtech MARS 3.32, Graphpad Prism 10.6.1, and Microsoft Excel (version 2602). BRET ratios were calculated by taking the ratio of the two channels (I_610nm_/I_460nm_). The maximal BRET ratio for each well over the first 14 min (7 kinetic measurements) was used to generate concentration-response plots. The concentration-response data were fit to a three-parameter sigmoidal curves, and the fitted top and bottom values for the wild-type, nanoluc-fused receptor (Nluc-PTH1R) were used to normalize the data to 100% and 0%, respectively. The technical replicates of the normalized data were averaged, and these averaged values were grouped and fitted to three parameter sigmoidal curves. Maximal luminescence values (I_460nm_) over the entire measurement period for each well were averaged for each biological replicate to estimate relative expression levels.

## Acknowledgements

This work was supported by the Australian Research Council (ARC, DE250101183 to B.P.C.; IC200100052 to P.M.S and D.W), National Health and Medical Research Council (NHMRC, Ideas Grants, 1184726 and 2038906 to D.W and B.P.C.) P.M.S (ID: 2025694) and D.W (ID: 2026300) are National Health and Medical Research Council of Australia Leadership Fellows and Investigator grant holders. Work at UW-Madison was supported by the US NIH (R35 GM151985, to S.H.G.). The authors thank Qiuyan Chen, Anthony A. Kossiakoff, and John J.G. Tesmer for the construct encoding Fab7. High-performance computing was supported by Monash M3. Cryo-EM samples were imaged at the Bio21 Advanced Microscopy Facility (The University of Melbourne) and at the Monash Ramaciotti Centre for Cryo-Electron Microscopy. The authors thank Hari Venugopal for assistance with 300 kV data collection at the Monash Ramaciotti Centre.

---

**Figure S1:**
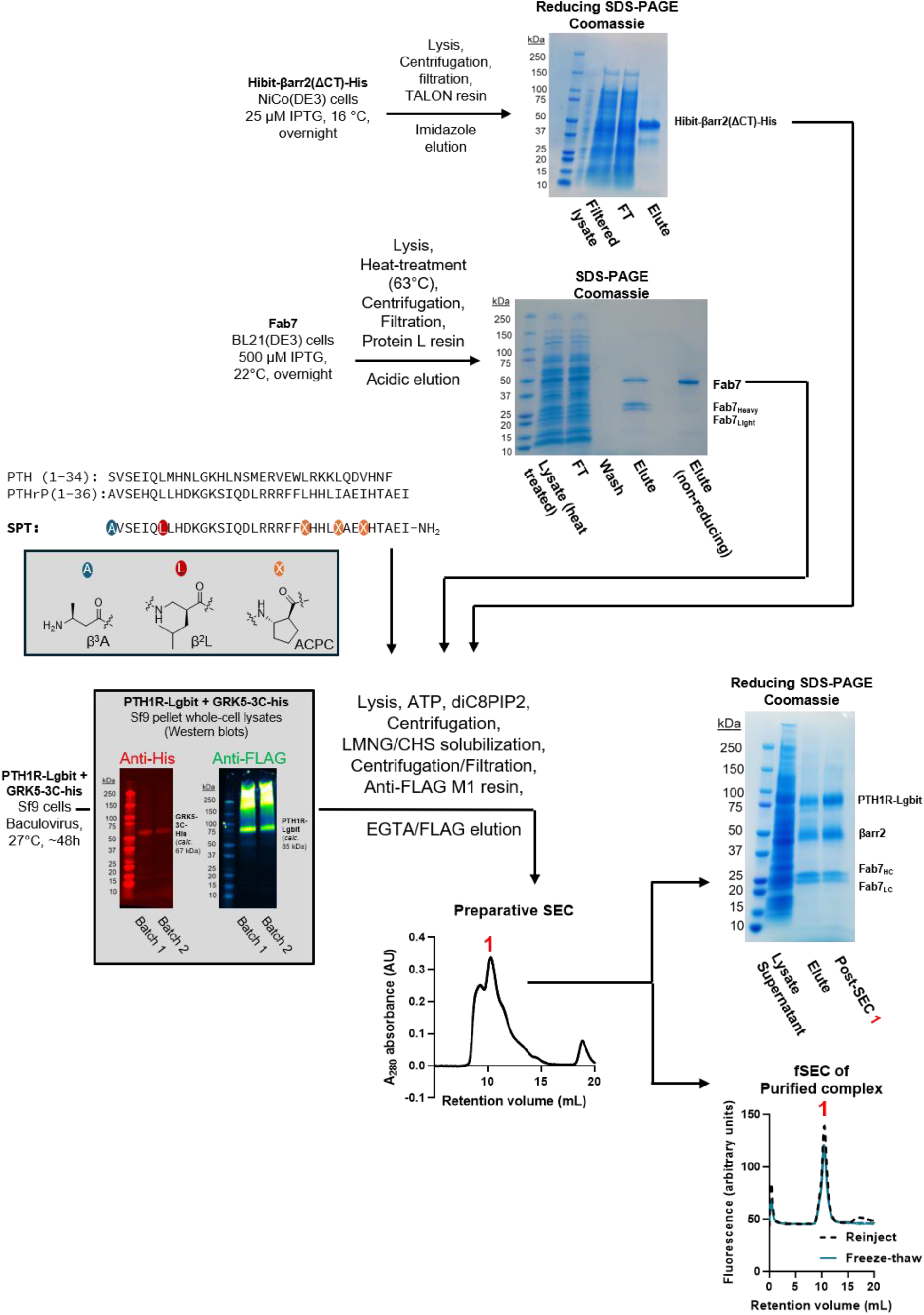
An overview of the biochemistry workflow to generate a complex containing PTH1R, βarr2, and Fab7. FT indicates affinity resin flow through. The western blots show samples from two separate batches (batch 1 and batch 2, made from 2L and 1.5L of Sf9 cell culture, respectively) after infection, 48h incubation, and harvest via centrifugation. Sf9 cells from batch 2 were used for the complex preparation shown. For the sample labeled post-SEC 1, two fractions (0.3 mL each) were collected near the retention volume indicated by the red 1 in the preparative SEC trace. For the fluorescence-detected size-exclusion chromatography, the dashed trace shows a chromatograph of the concentrated complex following purification. The solid blue trace shows the same sample, however, the sample was flash frozen in liquid nitrogen and thawed before reinjection.

**Figure S2:**
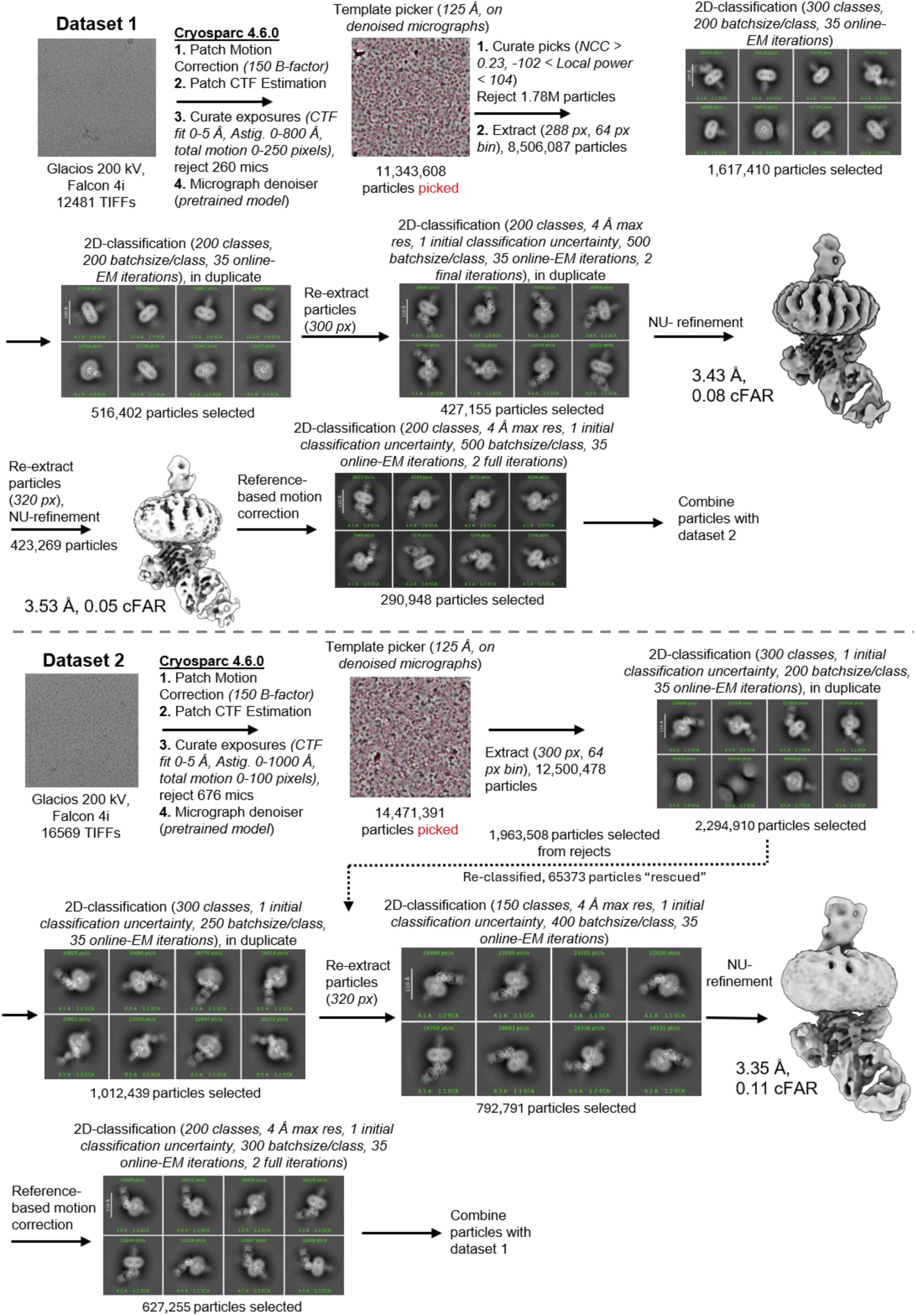
Preprocessing steps for PTH1R/βarr2 datasets 1 and 2 (above and below the dashed line, respectively). The representative micrographs have dimensions of 352 nm x 352 nm. With respect to 2D-classification, “in duplicate” refers to classification that was performed twice in parallel with identical parameters (except for the seed for random number generation). Classes were selected for each job, and the union of the two sets was taken forward. cFAR indicates conical FSC Area ratio. Initial models for refinements and templates for picking were generated using low resolution reconstructions of particles derived from blob picking. Custom parameters for cryoSPARC jobs are shown in italicized text. Ptlcs, px, astig. res, and NU are abbreviations for particles, pixels, astigmatism, resolution, and non-uniform, respectively.

**Figure S3:**
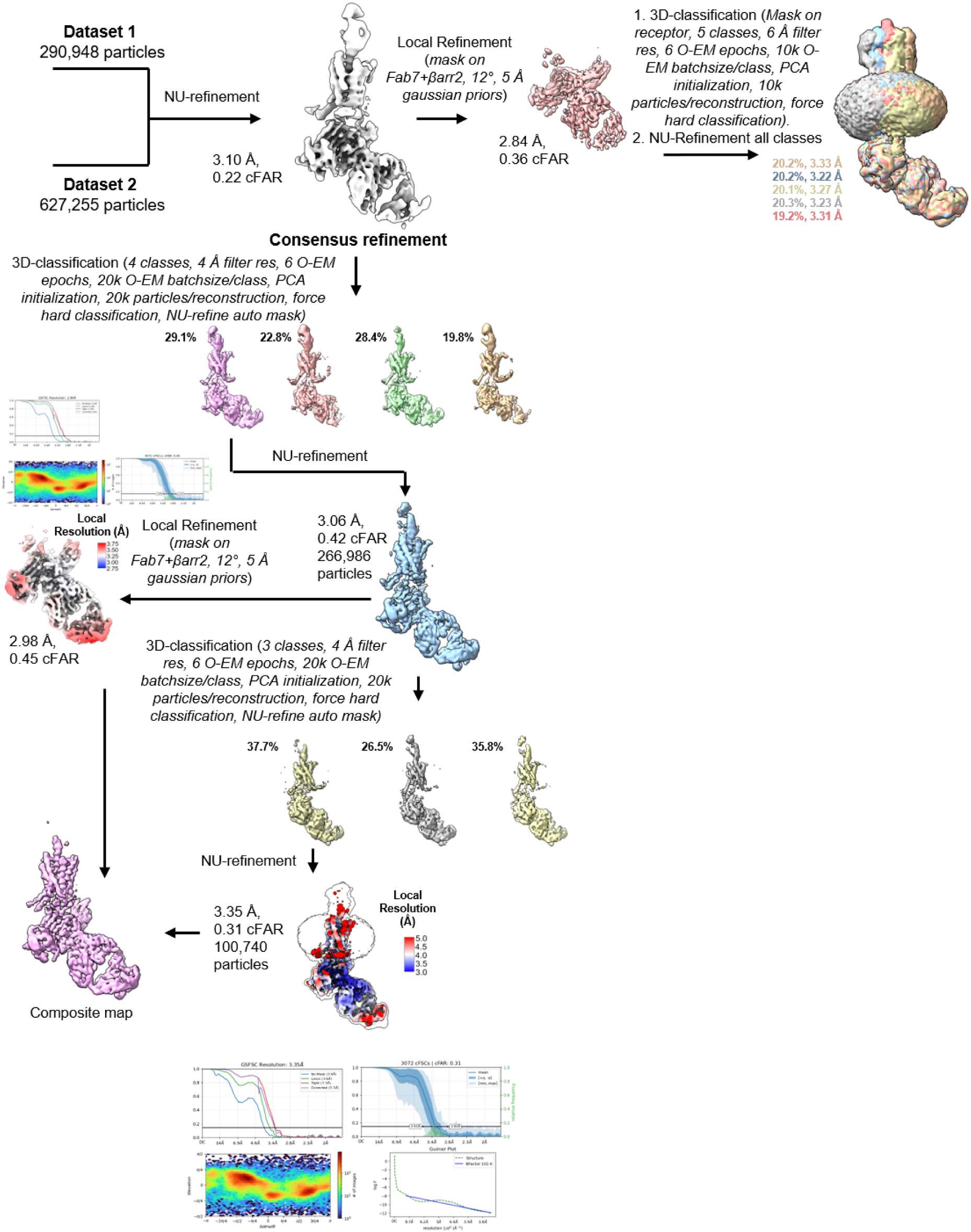
An overview of PTH1R/βarr2 cryo-EM data processing steps starting with combining particles from datasets 1 and 2 (from Fig. S2). Resolutions were estimated by cryoSPARC using gold-standard 0.143 FSC threshold (GSFSC). cFAR indicates conical FSC Area ratio. The elevation vs azimuth heatmaps shows distributions of particle view directions. Custom parameters for cryoSPARC jobs are shown in italicized text. PCA, O-EM, res, and NU are abbreviations for principal component analysis, online expectation-maximization, resolution, and non-uniform, respectively.

**Figure S4:**
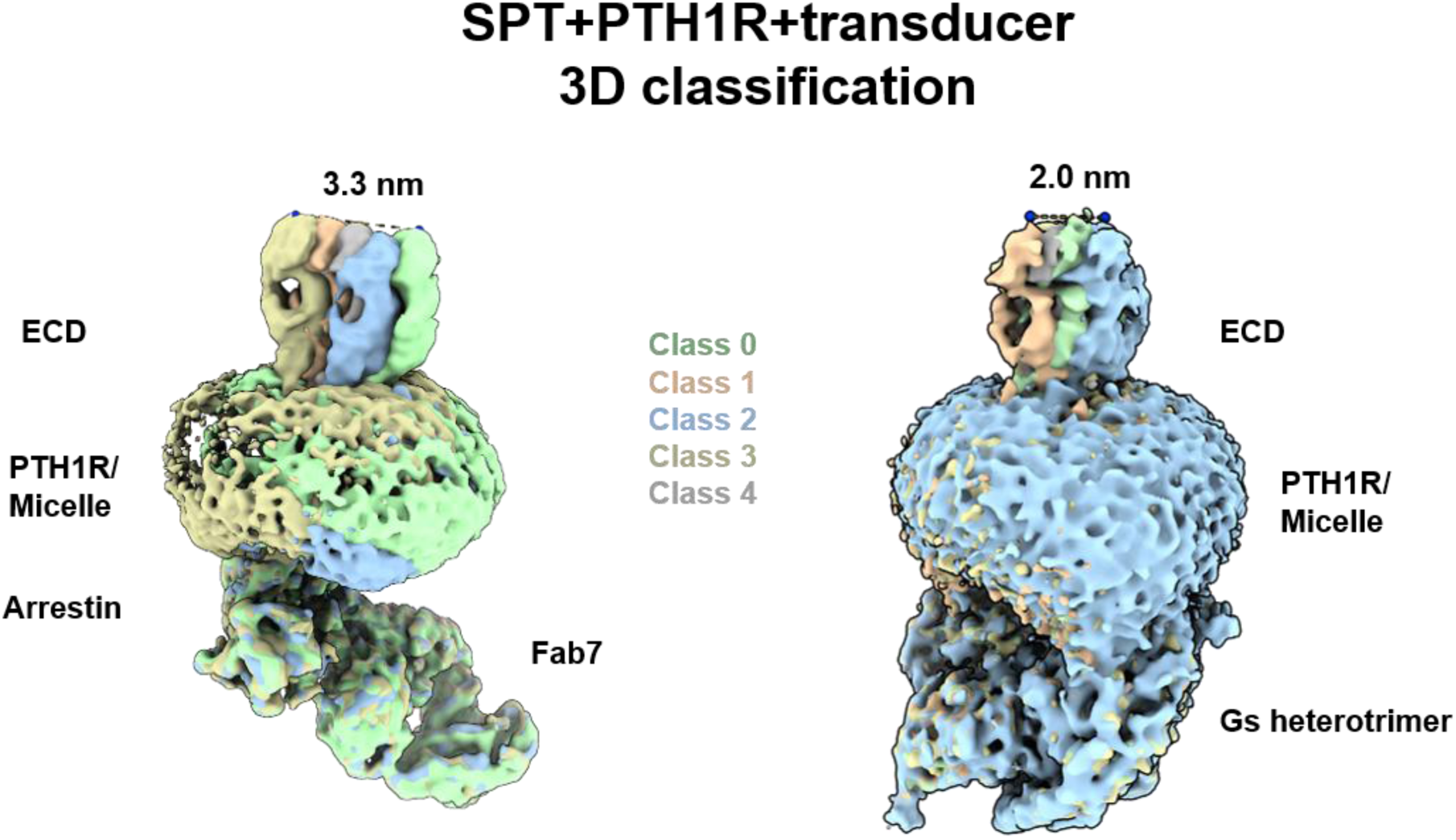
A comparison of the dynamics of the SPT-bound Gs-coupled PTH1R (right) and βarr-2 (left). The distances between the 3D markers (blue spheres) are shown by dashed lines. Maps were aligned on the transducer (either Gs heterotrimer or arrestin) using a reference volume generated from either a model of arrestin or G protein heterotrimer (using the ChimeraX molmap command with a 3 Å lowpass filter).

**Figure S5:**
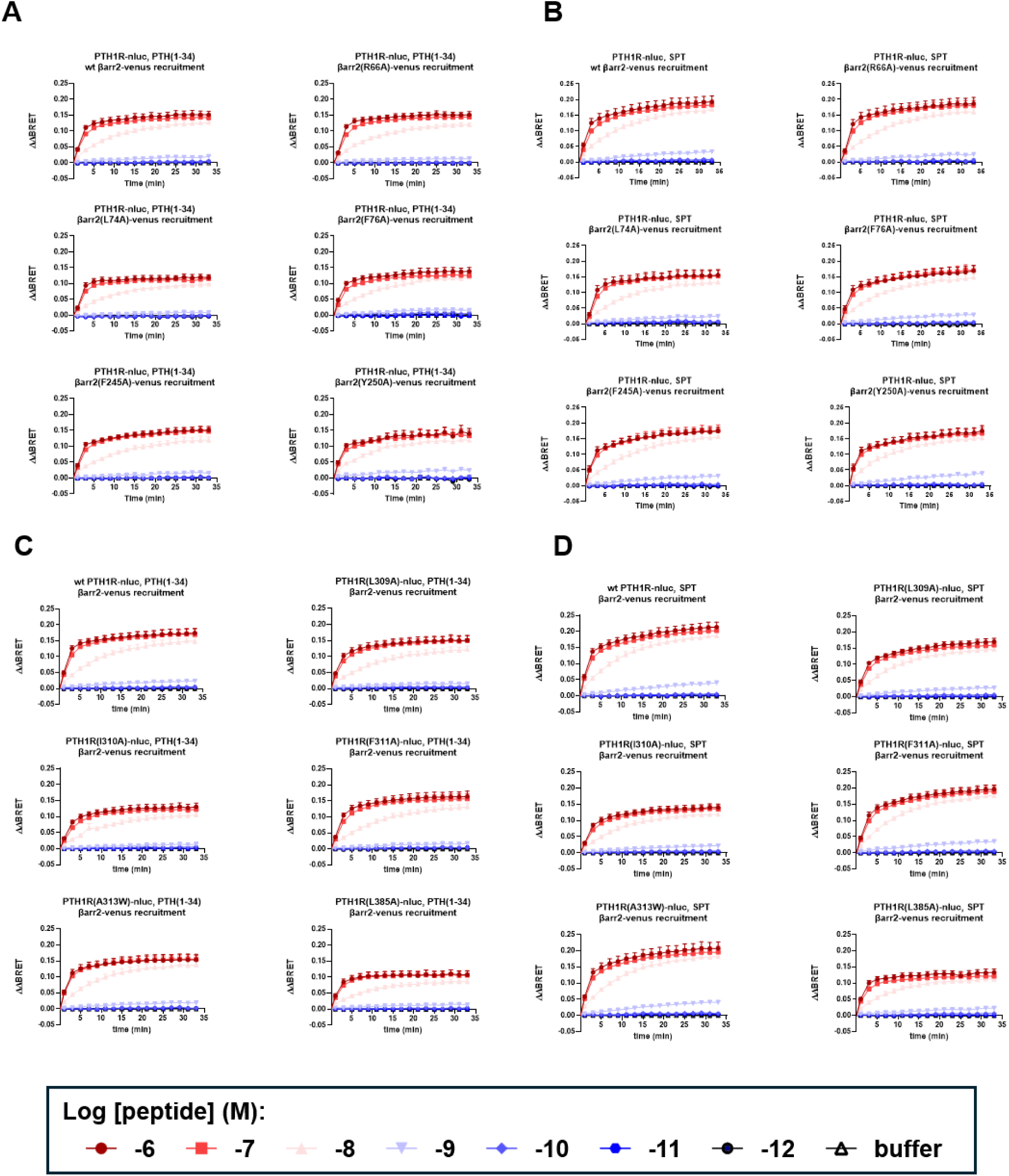
Time courses for BRET-based PTH1R/βarr-2 recruitment assays in HEK293A cells. The numbers in keys indicate peptide concentrations in Log(molar). (A,C) Time-course, baseline-subtracted BRET measurements in response to PTH(1-34). Assays were performed in duplicate with n = 4 (A) or n = 5 (C) except for A313W, where n = 4, independent replicates (B,D) Time-course, baseline-subtracted BRET measurements in response to SPT. Assays were performed in duplicate with n = 4 (B) or n = 5 (D) except for A313W and F311A, where n = 4, independent replicates. All errors are SEM.

**Figure S6:**
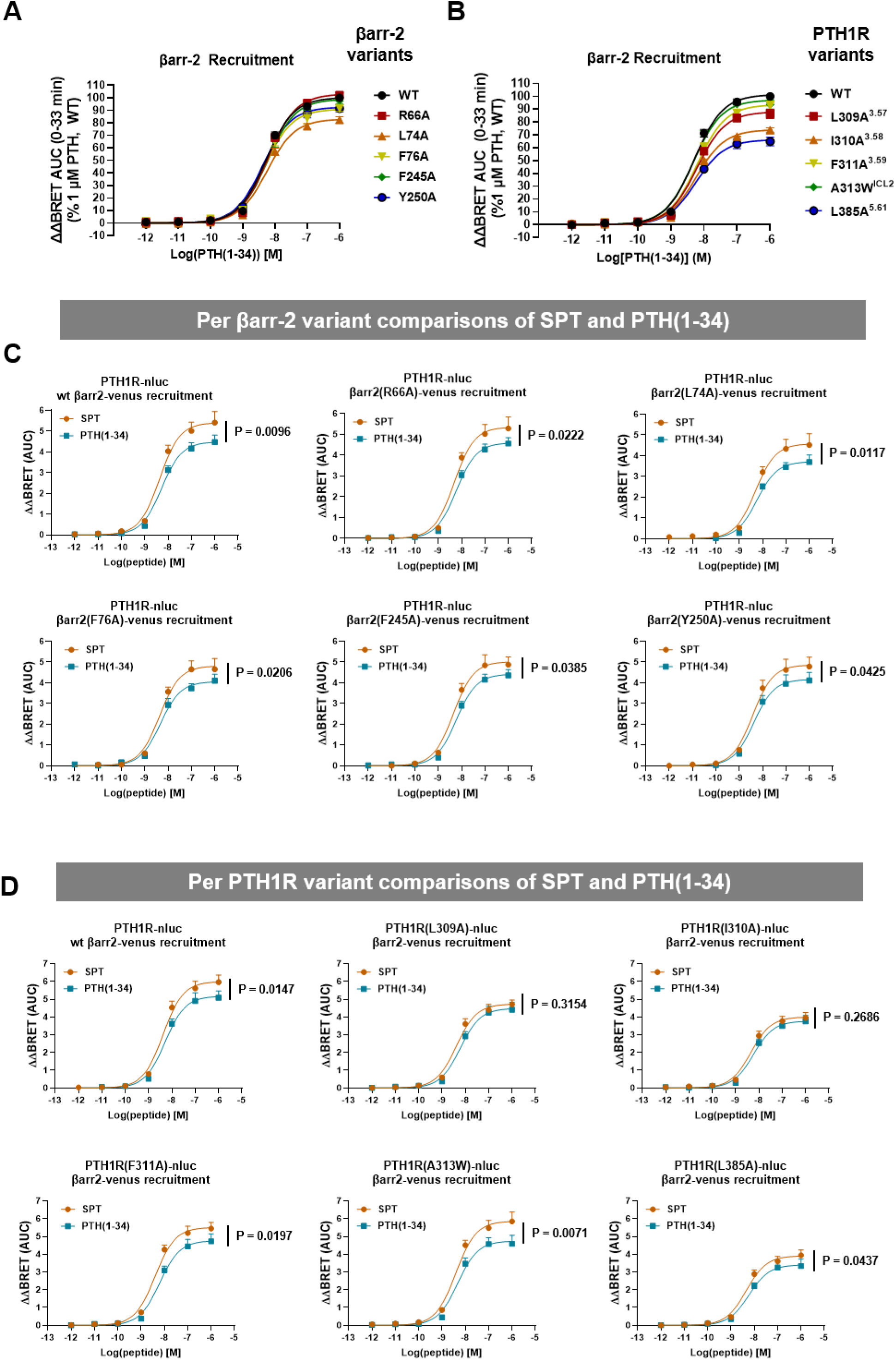
(A) PTH(1-34) induced recruitment of βarr2-Venus variants to wild-type PTH1R-nluc. n = 4 biological replicates in duplicate. (B) PTH(1-34) induced recruitment of wild-type βarr2-Venus to PTH1R-nluc variants. n = 5 biological replicates in duplicate, except n = 4 for A313W. (C) Comparisons of SPT and PTH(1-34) for βarr2 recruitment with βarr2 mutants. N = 4 in duplicate (D) Comparisons of SPT and PTH(1-34) for βarr2 recruitment with PTH1R mutants. N = 5 in duplicate, except for A313W, where n = 4, and except for except for F311A for SPT, where n = 4 independent replicates. All errors show SEM. P values were generated using unpaired, two-tailed t-tests between fitted maximal responses with estimated standard errors.

**Figure S7:**
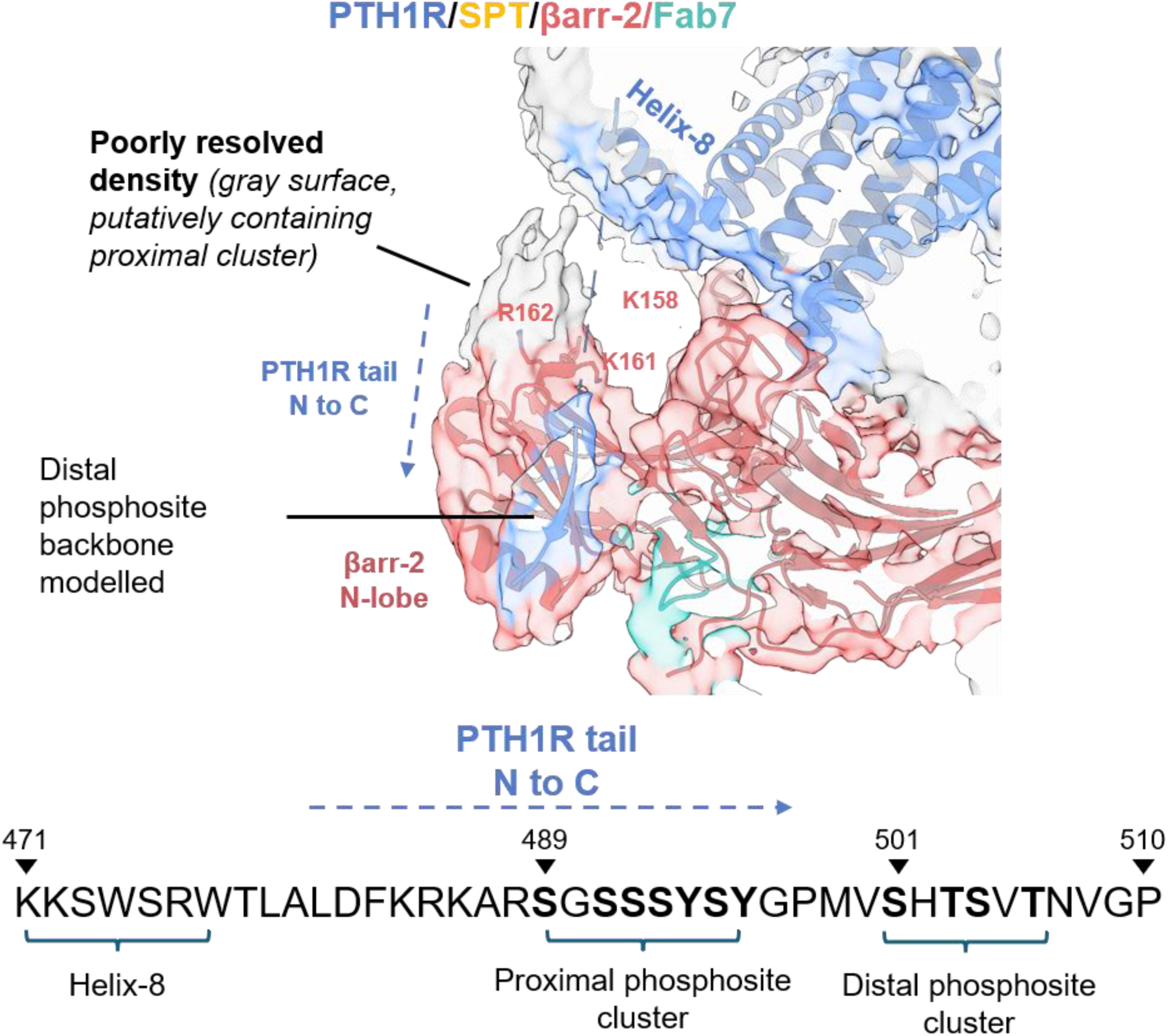
Putative density for the PTH1R phosphopeptide tail at a lower map threshold. The map is shown as a translucent surface, colored by proximity to the model. Unmodelled density is shown in gray. The density K158 was modelled as a stubbed sidechain. An excerpt from the C-terminal region of PTH1R is shown below with residue numbers indicated by black arrows. Bolded characters highlight canonically phosphorylated residues within the two clusters. The dashed, blue arrow is shown to show the relative orientation of the PTH1R C-terminal tail.

**Figure S8:**
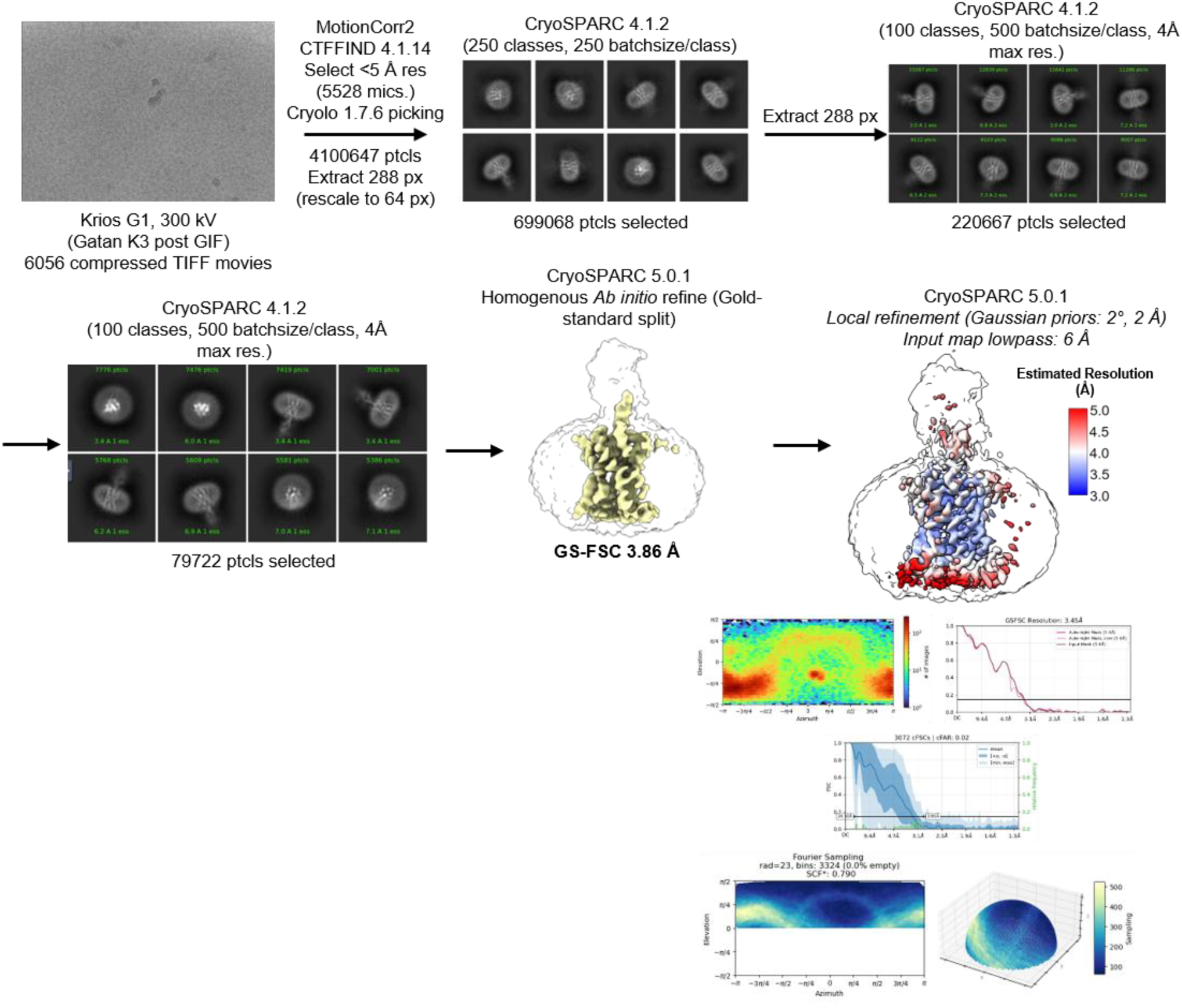
An overview of the cryo-EM data processing steps for the SPT-bound PTH1R (no transducer). cFAR indicates conical FSC Area ratio. SCF* indicates sampling compensation factor. The elevation vs azimuth heatmap shows a distribution of particle view directions.

**Table S1:** Cryo-EM imaging, reconstruction, and modelling parameters and statistics. *Guiner B factor estimated by CryoSPARC. a indicates a value from dataset 1. b indicates a value from dataset 2. – indicates a not applicable or not determined value.

| **Imaging** | ***PTH1R/SPT*** | ***PTH1R/SPT/βarr2/Fab7***<br>*(consensus)* | ***PTH1R/SPT/βarr2/Fab7***<br>*(βarr2/Fab7 local refine 2)* | ***PTH1R/SPT/βarr2/Fab7***<br>*(Best complex class)* | ***PTH1R/SPT/βarr2/Fab7***<br>*(Composite)* |
|---|---|---|---|---|---|
| Magnification | 130,000 | 120,000 | 120,000 | 120,000 | 120,000 |
| Accelerating voltage | 300 kV | 200 kV | 200 kV | 200 kV | 200 kV |
| Electron exposure (e<sup>-</sup>/Å<sup>2</sup>) | 60 | 50 | 50 | 50 | 50 |
| Exposure time (s) | 3.41 | 5.1,<sup>a</sup> 6.44<sup>b</sup> | 5.1,<sup>a</sup> 6.44<sup>b</sup> | 5.1,<sup>a</sup> 6.44<sup>b</sup> | 5.1,<sup>a</sup> 6.44<sup>b</sup> |
| Movie frames | 60 | 44 | 44 | 44 | 44 |
| Pixel size (Å) | 0.65 | 0.86 | 0.86 | 0.86 | 0.86 |
| AFIS | Yes | Yes | Yes | Yes | Yes |
| Movies recorded | 6056 | 12,481<sup>a</sup> + 16,569<sup>b</sup> | 12,481<sup>a</sup> + 16,569<sup>b</sup> | 12,481<sup>a</sup> + 16,569<sup>b</sup> | 12,481<sup>a</sup> + 16,569<sup>b</sup> |
| **Processing** |  |  |  |  |  |
| Symmetry imposed | C1 | C1 | C1 | C1 | - |
| Initial particle images (no.) | 4,100,647 | 8,506,087<sup>a</sup> + 12,500,478<sup>b</sup> | 8,506,087<sup>a</sup> + 12,500,478<sup>b</sup> | 8,506,087<sup>a</sup> + 12,500,478<sup>b</sup> | - |
| Final particle images (no.) | 79,722 | 918,203 | 266,986 | 100,740 | - |
| Resolution (Å) | 3.45 | 3.10 | 2.98 | 3.35 | - |
| FSC threshold | 0.143 | 0.143 | 0.143 | 0.143 | - |
| **Map Refinement** |  |  |  |  |  |
| Initial model used | *Ab Initio* | *Ab Initio* | *Ab Initio* | *Ab Initio* | - |
| B-factor* | 72.4 | 142.4 | 104.8 | 102.6 | - |
| **Model composition** |  |  |  |  |  |
| Chains | 2 | - | - | - | 5 |
| Non-Hydrogen Atoms | 1804 | - | - | - | 8237 |
| Protein residues | 248 | - | - | - | 1086 |
| Ligands | 2 | - | - | - | 4 |
| **RMSDs** |  |  |  |  |  |
| Bond length (Å) | 0.007 | - | - | - | 0.006 |
| Bond angles (°) | 1.203 | - | - | - | 0.728 |
| **Validation** |  |  |  |  |  |
| MolProbity score | 1.88 | - | - | - | 1.88 |
| Clashscore | 7.01 | - | - | - | 8.97 |
| Rotamer outliers (%) | 1.39 | - | - | - | 0 |
| **Ramachandran plot** |  |  |  |  |  |
| Favored (%) | 94.42 | - | - | - | 94.06 |
| Allowed (%) | 5.58 | - | - | - | 5.66 |
| Disallowed (%) | 0 | - | - | - | 0.28 |

**Table S2:** Tabulated measurements from BRET-based β-arr2-Venus (wild-type or mutant) recruitment experiments to PTH1R (wild-type). Assays were performed in HEK293A cells. pEC_50_ indicates the negative logarithm of the half-maximal effective concentration (in molar). Max (%) indicates the maximal ligand-induced response (100% represents the wild-type β-arr2 response with 1 µM agonist treatment. SPT and PTH were normalized separately.) derived from curve fitting. Basal BRET values indicate average BRET ratios measured prior to agonist addition. P values were generated using one-way ANOVA with Dunnett’s post test compared to the wild type value the relevant agonist (i.e. one-way ANOVA analyses were performed separately for SPT and PTH datasets). N/A indicates not applicable. * indicates P < 0.05. SEM values for curve parameters were estimated from grouped data. n indicates the number of individual experiments.

|  | **Agonist induced β-arr2-Venus recruitment to PTH1R-Nluc** |  |  |  |  |  |  |  |  |  |  |
| **β-arr2 variant** | **Agonist** | **pEC<sub>50</sub>** | **pEC<sub>50</sub> SEM** | **P value** | **Max (%)** | **Max (%) SEM** | **P value** | **basal BRET** | **basal BRET SEM** | **P value** | **n** |
|---|---|---|---|---|---|---|---|---|---|---|---|
| Wild-type | PTH | 8.28 | 0.04 | N/A | 100.3 | 1.6 | N/A | 0.28 | 0.03 | N/A | 4 |
| R66A | PTH | 8.23 | 0.04 | 0.8821 | 103 | 1.7 | 0.7656 | 0.28 | 0.03 | 0.9944 | 4 |
| L74A | PTH | 8.25 | 0.05 | 0.9876 | 83* | 1.7 | <0.0001 | 0.29 | 0.04 | 0.11 | 4 |
| F76A | PTH | 8.32 | 0.06 | 0.965 | 91* | 2.2 | 0.0107 | 0.28 | 0.03 | >0.9999 | 4 |
| F245A | PTH | 8.24 | 0.05 | 0.9496 | 99 | 2.2 | 0.9813 | 0.28 | 0.03 | 0.9998 | 4 |
| Y250A | PTH | 8.37 | 0.05 | 0.5708 | 92.5* | 1.8 | 0.0367 | 0.27 | 0.04 | 0.1658 | 4 |
| Wild-type | SPT | 8.37 | 0.04 | N/A | 100 | 1.7 | N/A | 0.32 | 0.03 | N/A | 4 |
| R66A | SPT | 8.33 | 0.06 | 0.9725 | 98.9 | 2.2 | 0.9875 | 0.31 | 0.03 | >0.9999 | 4 |
| L74A | SPT | 8.32 | 0.05 | 0.9207 | 84.2* | 1.5 | <0.0001 | 0.32 | 0.04 | 0.9999 | 4 |
| F76A | SPT | 8.38 | 0.05 | >0.9999 | 88.9* | 1.7 | 0.0014 | 0.31 | 0.03 | >0.9999 | 4 |
| F245A | SPT | 8.35 | 0.04 | 0.9988 | 93* | 1.3 | 0.0463 | 0.34 | 0.03 | 0.9852 | 4 |
| Y250A | SPT | 8.43 | 0.06 | 0.8894 | 89.8* | 2 | 0.0031 | 0.3 | 0.03 | 0.998 | 4 |

**Table S3:**
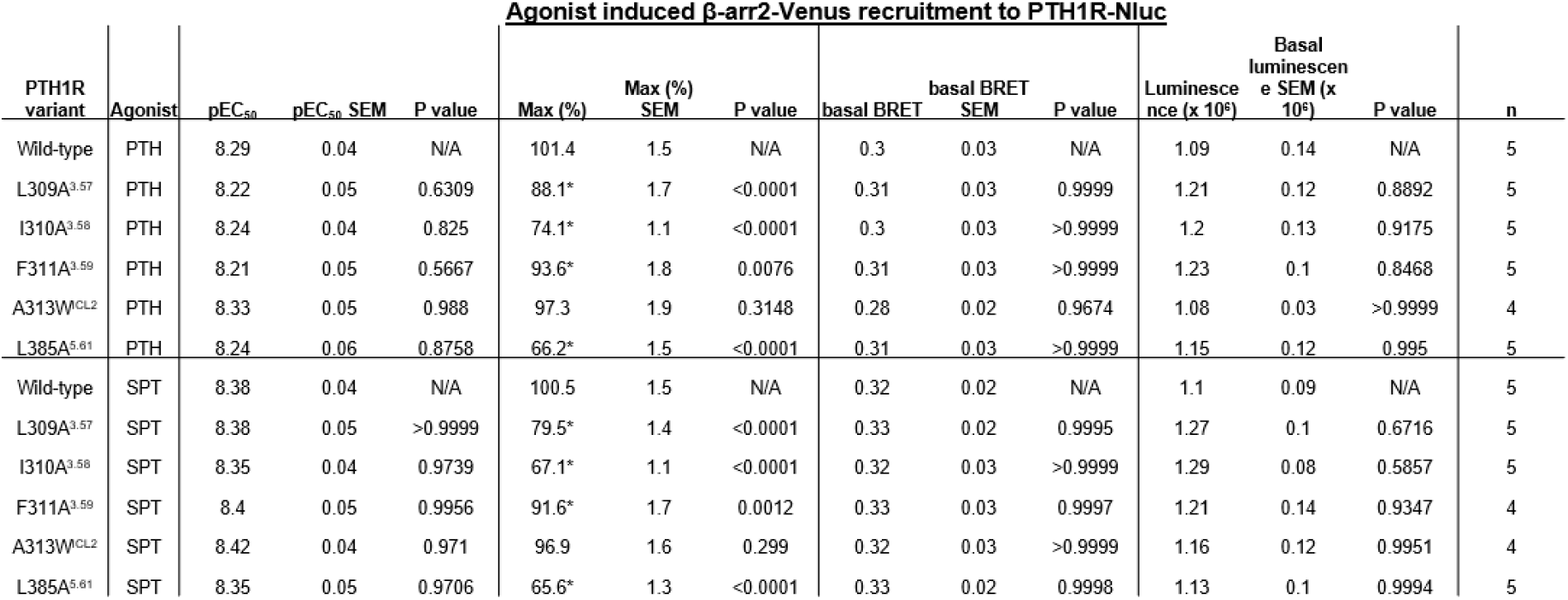
Tabulated measurements from BRET-based β-arr2-Venus (wild-type) recruitment experiments to PTH1R-Nluc (wild-type or mutant). Assays were performed in HEK293A cells using either PTH or SPT as an agonist. pEC_50_ indicates the negative logarithm of the half-maximal effective concentration (in molar). Max (%) indicates the maximal ligand induced response (100% represents the wild-type β-arr2 response with 1 µM agonist treatment) derived from curve fitting. Basal BRET values indicate average BRET ratios measured prior to agonist addition. Luminescence values were determined by averaging the response (475 nm channel) from all wells and timepoints containing the specified construct prior to agonist addition. P values were generated using one-way ANOVA with Dunnett’s post test compared to the wild type value. N/A indicates not applicable. * indicates P < 0.05. SEM values for curve fit parameters were estimated from grouped data. n indicates the number of individual experiments.

**Table S4:**
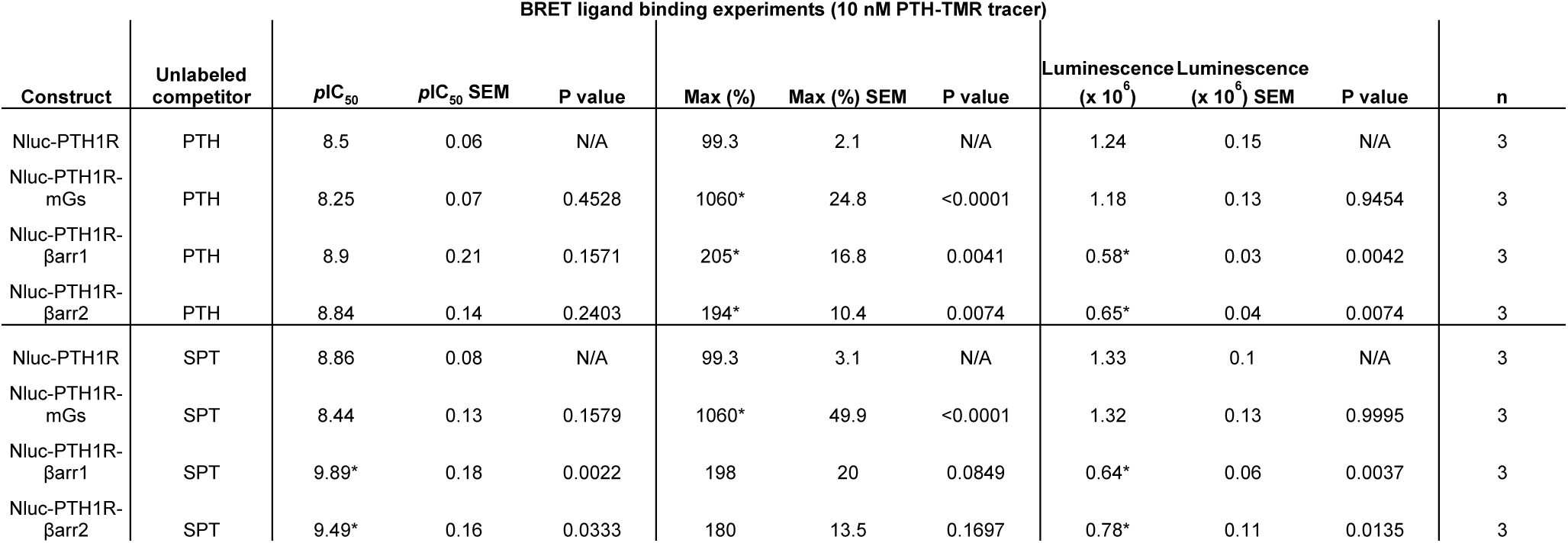
Tabulated measurements from BRET-based competition ligand-binding using Nluc-PTH1R constructs. PTH(1-34) was used as an unlabeled competitor and 10 nM PTH-TMR was used as a tracer ligand. pIC_50_ indicates the negative logarithm of the half-maximal inhibitory concentration (in molar). Max % indicates the fitted, normalized BRET value (*i*.*e*. baseline or in the absence of competitor). Luminescence values were determined by averaging the maximal response (460 nm channel) from all wells and timepoints containing the specified construct. N/A indicates not applicable. SEM values for curve fit parameters were estimated from grouped data. P values were generated using one-way ANOVA with Dunnett’s post test compared to the Nluc-PTH1R (without a transducer fusion) value for that peptide (PTH and SPT were analyzed separately). * indicates P < 0.05. n = number of individual experiments.

| **Construct** | **Unlabeled competitor** | ***p*IC<sub>50</sub>** | ***p*IC<sub>50</sub> SEM** | **P value** | **Max (%)** | **Max (%) SEM** | **P value** | **Luminescence (x 10<sup>6</sup>)** | **Luminescence (x 10<sup>6</sup>) SEM** | **P value** | **n** |
|---|---|---|---|---|---|---|---|---|---|---|---|
| Nluc-PTH1R | PTH | 8.5 | 0.06 | N/A | 99.3 | 2.1 | N/A | 1.24 | 0.15 | N/A | 3 |
| Nluc-PTH1R-mGs | PTH | 8.25 | 0.07 | 0.4528 | 1060* | 24.8 | <0.0001 | 1.18 | 0.13 | 0.9454 | 3 |
| Nluc-PTH1R-βarr1 | PTH | 8.9 | 0.21 | 0.1571 | 205* | 16.8 | 0.0041 | 0.58* | 0.03 | 0.0042 | 3 |
| Nluc-PTH1R-βarr2 | PTH | 8.84 | 0.14 | 0.2403 | 194* | 10.4 | 0.0074 | 0.65* | 0.04 | 0.0074 | 3 |
| Nluc-PTH1R | SPT | 8.86 | 0.08 | N/A | 99.3 | 3.1 | N/A | 1.33 | 0.1 | N/A | 3 |
| Nluc-PTH1R-mGs | SPT | 8.44 | 0.13 | 0.1579 | 1060* | 49.9 | <0.0001 | 1.32 | 0.13 | 0.9995 | 3 |
| Nluc-PTH1R-βarr1 | SPT | 9.89* | 0.18 | 0.0022 | 198 | 20 | 0.0849 | 0.64* | 0.06 | 0.0037 | 3 |
| Nluc-PTH1R-βarr2 | SPT | 9.49* | 0.16 | 0.0333 | 180 | 13.5 | 0.1697 | 0.78* | 0.11 | 0.0135 | 3 |

## References

1. Smith, J. S. & Rajagopal, S. The β-Arrestins: Multifunctional Regulators of G Protein-coupled Receptors*. J. Biol. Chem. 291, 8969–8977 (2016).

2. Cheloha, R. W., Gellman, S. H., Vilardaga, J.-P. & Gardella, T. J. PTH receptor-1 signalling—mechanistic insights and therapeutic prospects. Nat. Rev. Endocrinol. 11, 712–724 (2015).

3. Castro, M., Nikolaev, V. O., Palm, D., Lohse, M. J. & Vilardaga, J.-P. Turn-on switch in parathyroid hormone receptor by a two-step parathyroid hormone binding mechanism. Proc. Natl. Acad. Sci. 102, 16084–16089 (2005).

4. Zhao, L.-H. et al. Structure and dynamics of the active human parathyroid hormone receptor-1. Science 364, 148–153 (2019).

5. Cary, B. P. et al. Molecular insights into peptide agonist engagement with the PTH receptor. Structure 31, 668–676.e5 (2023).

6. Kim, T. W. et al. Altered Intracellular Trafficking as a Mechanism for Prolonged Duration of G Protein-Coupled Receptor Activation. J. Am. Chem. Soc. 10.1021/jacs.6c02192 (2026) doi:10.1021/jacs.6c02192.

7. Kobayashi, K. et al. Class B1 GPCR activation by an intracellular agonist. Nature 618, 1085–1093 (2023).

8. Kobayashi, K. et al. Endogenous ligand recognition and structural transition of a human PTH receptor. Mol. Cell 82, 3468–3483.e5 (2022).

9. Zhao, L. et al. Molecular recognition of two endogenous hormones by the human parathyroid hormone receptor-1. Acta Pharmacol. Sin. 10.1038/s41401-022-01032-z (2022) doi:10.1038/s41401-022-01032-z.

10. Cary, B. P. et al. New Insights into the Structure and Function of Class B1 GPCRs. Endocr. Rev. 44, 492–517 (2023).

11. Kee, T. R. et al. The multifaceted functions of β-arrestins and their therapeutic potential in neurodegenerative diseases. Exp. Mol. Med. 56, 129–141 (2024).

12. Zhu, L. et al. Hepatic **β**-arrestin 2 is essential for maintaining euglycemia. J. Clin. Invest. 127, 2941–2945 (2017).

13. Liu, L., Rashid, M. & Wess, J. Regulation of GLP-1 and Glucagon Receptor Function by β-Arrestins in Metabolically Important Cell Types. Biochemistry 64, 978– 986 (2025).

14. Haider, R. S. et al. β-arrestin1 and 2 exhibit distinct phosphorylation-dependent conformations when coupling to the same GPCR in living cells. Nat. Commun. 13, 5638 (2022).

15. McNeill, S. M. et al. The role of G protein-coupled receptor kinases in GLP-1R β-arrestin recruitment and internalisation. Biochem. Pharmacol. 222, 116119 (2024).

16. Ghosh, E. et al. Conformational Sensors and Domain Swapping Reveal Structural and Functional Differences between β-Arrestin Isoforms. Cell Rep. 28, 3287–3299.e6 (2019).

17. Duan, J. et al. Cryo-EM structure of an activated VIP1 receptor-G protein complex revealed by a NanoBiT tethering strategy. Nat. Commun. 11, 4121 (2020).

18. Orsini, M. J. & Benovic, J. L. Characterization of Dominant Negative Arrestins That Inhibit β2-Adrenergic Receptor Internalization by Distinct Mechanisms *. J. Biol. Chem. 273, 34616–34622 (1998).

19. Kim, Y. J. et al. Crystal structure of pre-activated arrestin p44. Nature 497, 142– 146 (2013).

20. Pitcher, J. A. et al. Phosphatidylinositol 4,5-Bisphosphate (PIP2)-enhanced G Protein-coupled Receptor Kinase (GRK) Activity: LOCATION, STRUCTURE, AND REGULATION OF THE PIP2 BINDING SITE DISTINGUISHES THE GRK SUBFAMILIES *. J. Biol. Chem. 271, 24907–24913 (1996).

21. Liu, S., et al. Altered signaling at the PTH receptor via modified agonist contacts with the extracellular domain provides a path to prolonged agonism in vivo. Proc. Natl. Acad. Sci. 119, e2212736119 (2022).

22. Chen, Q. et al. Effect of phosphorylation barcodes on arrestin binding to a chemokine receptor. Nature 643, 280–287 (2025).

23. Wehbi, V. L. et al. Noncanonical GPCR signaling arising from a PTH receptor– arrestin–Gβγ complex. Proc. Natl. Acad. Sci. 110, 1530–1535 (2013).

24. Feinstein, T. N. et al. Retromer terminates the generation of cAMP by internalized PTH receptors. Nat. Chem. Biol. 7, 278–284 (2011).

25. Shukla, A. K. et al. Visualization of arrestin recruitment by a G-protein-coupled receptor. Nature 512, 218–222 (2014).

26. Wootten, D., Simms, J., Miller, L. J., Christopoulos, A. & Sexton, P. M. Polar transmembrane interactions drive formation of ligand-specific and signal pathway-biased family B G protein-coupled receptor conformations. Proc. Natl. Acad. Sci. 110, 5211–5216 (2013).

27. Zindel, D. et al. Identification of key phosphorylation sites in PTH1R that determine arrestin3 binding and fine-tune receptor signaling. Biochem. J. 473, 4173– 4192 (2016).

28. Aydin, Y. et al. Structural details of a Class B GPCR-arrestin complex revealed by genetically encoded crosslinkers in living cells. Nat. Commun. 14, 1151 (2023).

29. Shukla, A. K. et al. Structure of active β-arrestin-1 bound to a G-protein-coupled receptor phosphopeptide. Nature 497, 137–141 (2013).

30. Maharana, J. et al. Structural snapshots uncover a key phosphorylation motif in GPCRs driving β-arrestin activation. Mol. Cell 83, 2091–2107.e7 (2023).

31. Min, K. et al. Crystal Structure of β-Arrestin 2 in Complex with CXCR7 Phosphopeptide. Structure 28, 1014–1023.e4 (2020).

32. Thomsen, A. R. B. et al. GPCR-G Protein-β-Arrestin Super-Complex Mediates Sustained G Protein Signaling. Cell 166, 907–919 (2016).

33. Lally, C. C. M., Bauer, B., Selent, J. & Sommer, M. E. C-edge loops of arrestin function as a membrane anchor. Nat. Commun. 8, 14258 (2017).

34. Staus, D. P. et al. Structure of the M2 muscarinic receptor–β-arrestin complex in a lipid nanodisc. Nature 579, 297–302 (2020).

35. Grimes, J. et al. Plasma membrane preassociation drives β-arrestin coupling to receptors and activation. Cell 186, 2238–2255.e20 (2023).

36. Chen, K. et al. Tail engagement of arrestin at the glucagon receptor. Nature 620, 904–910 (2023).

37. Huang, W. et al. Structure of the neurotensin receptor 1 in complex with β-arrestin 1. Nature 579, 303–308 (2020).

38. Sun, D. et al. Molecular mechanism of the arrestin-biased agonism of neurotensin receptor 1 by an intracellular allosteric modulator. Cell Res. 35, 284–295 (2025).

39. Janetzko, J. et al. Membrane phosphoinositides regulate GPCR-β-arrestin complex assembly and dynamics. Cell 185, 4560–4573.e19 (2022).

40. Pacheco, J. et al. Fast-diffusing receptor collisions with slow-diffusing peptide ligand assemble the ternary parathyroid hormone–GPCR–arrestin complex. Nat. Commun. 15, 10499 (2024).

41. Zhao, L.-H. et al. Conserved class B GPCR activation by a biased intracellular agonist. Nature 1–3 (2023) doi:10.1038/s41586-023-06467-w.

42. Punjani, A., Rubinstein, J. L., Fleet, D. J. & Brubaker, M. A. cryoSPARC: algorithms for rapid unsupervised cryo-EM structure determination. Nat. Methods 14, 290–296 (2017).

43. Kim, K., Li, H. & Clarke, O. B. High-resolution ab initio reconstruction enables cryo-EM structure determination of small particles. 2025.09.08.674935 Preprint at 10.1101/2025.09.08.674935 (2025).

44. Ehrenmann, J. et al. High-resolution crystal structure of parathyroid hormone 1 receptor in complex with a peptide agonist. Nat. Struct. Mol. Biol. 25, 1086–1092 (2018).

45. Jazayeri, A. et al. Crystal structure of the GLP-1 receptor bound to a peptide agonist. Nature 546, 254–258 (2017).

46. Josephs, T. M. et al. Structure and dynamics of the CGRP receptor in apo and peptide-bound forms. Science 372, (2021).

47. Hilger, D. et al. Structural insights into differences in G protein activation by family A and family B GPCRs. Science 369, eaba3373 (2020).

48. Hall, M. P. et al. Engineered Luciferase Reporter from a Deep Sea Shrimp Utilizing a Novel Imidazopyrazinone Substrate. ACS Chem. Biol. 7, 1848–1857 (2012).

49. Yu, Z. et al. Kinetic and Thermodynamic Insights into Agonist Interactions with the Parathyroid Hormone Receptor-1 from a New NanoBRET Assay. ACS Chem. Biol. 17, 3148–3158 (2022).

50. Nehmé, R. et al. Mini-G proteins: Novel tools for studying GPCRs in their active conformation. PLOS ONE 12, e0175642 (2017).

51. Gurevich, V. V. & Gurevich, E. V. GPCR Signaling Regulation: The Role of GRKs and Arrestins. Front. Pharmacol. 10, (2019).

52. Dean, T. et al. Mechanisms of Ligand Binding to the Parathyroid Hormone (PTH)/PTH-Related Protein Receptor: Selectivity of a Modified PTH(1–15) Radioligand for GαS-Coupled Receptor Conformations. Mol. Endocrinol. 20, 931–943 (2006).

53. Napier-Khwaja, F. et al. Sulfo-DIBMA encapsulation uniquely preserves signalling-competent active states of Class B1 GPCRs, CGRP and PTH1 receptors in native-like nanodiscs. Biosci. Rep. BSR20260500 (2026) doi:10.1042/BSR20260500.

54. Gurevich, V. V., Pals-Rylaarsdam, R., Benovic, J. L., Hosey, M. M. & Onorato, J. J. Agonist-Receptor-Arrestin, an Alternative Ternary Complex with High Agonist Affinity. J. Biol. Chem. 272, 28849–28852 (1997).

55. Hattersley, G., Dean, T., Corbin, B. A., Bahar, H. & Gardella, T. J. Binding Selectivity of Abaloparatide for PTH-Type-1-Receptor Conformations and Effects on Downstream Signaling. Endocrinology 157, 141–149 (2016).

56. Cheloha, R. W., Maeda, A., Dean, T., Gardella, T. J. & Gellman, S. H. Backbone modification of a polypeptide drug alters duration of action in vivo. Nat. Biotechnol. 32, 653–655 (2014).

57. Peña, K. A., Savransky, S. & Lewis, B. Endosomal signaling via cAMP in parathyroid hormone (PTH) type 1 receptor biology. Mol. Cell. Endocrinol. 581, 112107 (2024).

58. Dean, T., Vilardaga, J.-P., Potts, J. T. & Gardella, T. J. Altered Selectivity of Parathyroid Hormone (PTH) and PTH-Related Protein (PTHrP) for Distinct Conformations of the PTH/PTHrP Receptor. Mol. Endocrinol. 22, 156–166 (2008).

59. Esbrit, P., Herrera, S., Portal-Núñez, S., Nogués, X. & Díez-Pérez, A. Parathyroid Hormone-Related Protein Analogs as Osteoporosis Therapies. Calcif. Tissue Int. 98, 359–369 (2016).

60. Ferrandon, S. et al. Sustained cyclic AMP production by parathyroid hormone receptor endocytosis. Nat. Chem. Biol. 5, 734–742 (2009).

61. Jorgensen, R., Martini, L., Schwartz, T. W. & Elling, C. E. Characterization of Glucagon-Like Peptide-1 Receptor β-Arrestin 2 Interaction: A High-Affinity Receptor Phenotype. Mol. Endocrinol. 19, 812–823 (2005).

62. Kovoor, A., Celver, J., Abdryashitov, R. I., Chavkin, C. & Gurevich, V. V. Targeted Construction of Phosphorylation-independent β-Arrestin Mutants with Constitutive Activity in Cells *. J. Biol. Chem. 274, 6831–6834 (1999).

63. Hornbeck, P. V. et al. PhosphoSitePlus: a comprehensive resource for investigating the structure and function of experimentally determined post-translational modifications in man and mouse. Nucleic Acids Res. 40, D261–D270 (2012).

64. Wen, T. et al. Molecular basis of β-arrestin coupling to the metabotropic glutamate receptor mGlu3. Nat. Chem. Biol. 21, 1262–1269 (2025).

65. Lee, Y. et al. Molecular basis of β-arrestin coupling to formoterol-bound β1-adrenoceptor. Nature 583, 862–866 (2020).

66. Cao, C. et al. Signaling snapshots of a serotonin receptor activated by the prototypical psychedelic LSD. Neuron 110, 3154–3167.e7 (2022).

67. Xie, W., Lai, J., Cai, H., Eric Xu, H. & Yin, W. Structural features of arrestin-mediated GPCR signaling. Med. Drug Discov. 24, 100201 (2024).

68. Clark, L. J. et al. Allosteric interactions in the parathyroid hormone GPCR– arrestin complex formation. Nat. Chem. Biol. 16, 1096–1104 (2020).

69. Zhao, L.-H. et al. Structural basis of PTH1R–β-arrestin core engagement reveals design principles for G-protein-biased therapeutics. Nat. Struct. Mol. Biol. 33, 868– 881 (2026).

70. Zhai, X. et al. Core conformation of arrestin coupling to parathyroid hormone type 1 receptor. Nat. Commun. 10.1038/s41467-026-72448-y (2026) doi:10.1038/s41467-026-72448-y.

71. Cai, H. et al. Noncanonical agonist-dependent and -independent arrestin recruitment of GPR1. Science 390, eadt8794 (2025).

72. Wootten, D., Miller, L. J., Koole, C., Christopoulos, A. & Sexton, P. M. Allostery and Biased Agonism at Class B G Protein-Coupled Receptors. Chem. Rev. 10.1021/acs.chemrev.6b00049 (2016) doi:10.1021/acs.chemrev.6b00049.

73. Russo, C. J. & Passmore, L. A. Ultrastable gold substrates: Properties of a support for high-resolution electron cryomicroscopy of biological specimens. J. Struct. Biol. 193, 33–44 (2016).

74. Zheng, S. Q. et al. MotionCor2: anisotropic correction of beam-induced motion for improved cryo-electron microscopy. Nat. Methods 14, 331–332 (2017).

75. Rohou, A. & Grigorieff, N. CTFFIND4: Fast and accurate defocus estimation from electron micrographs. J. Struct. Biol. 192, 216–221 (2015).

76. Wagner, T. et al. SPHIRE-crYOLO is a fast and accurate fully automated particle picker for cryo-EM. *Commun*. Biol. 2, (2019).

77. Adams, P. D. et al. PHENIX: a comprehensive Python-based system for macromolecular structure solution. Acta Crystallogr. D Biol. Crystallogr. 66, 213–221 (2010).

78. Evans, R. et al. Protein complex prediction with AlphaFold-Multimer. 2021.10.04.463034 Preprint at 10.1101/2021.10.04.463034 (2022).

79. Croll, T. I. ISOLDE: a physically realistic environment for model building into low-resolution electron-density maps. Acta Crystallogr. Sect. Struct. Biol. 74, 519–530 (2018).

80. Goddard, T. D. et al. UCSF ChimeraX: Meeting modern challenges in visualization and analysis. Protein Sci. Publ. Protein Soc. 27, 14–25 (2018).

81. Agirre, J. et al. The CCP4 suite: integrative software for macromolecular crystallography. Acta Crystallogr. Sect. Struct. Biol. 79, 449–461 (2023).

82. Emsley, P., Lohkamp, B., Scott, W. G. & Cowtan, K. Features and development of Coot. Acta Crystallogr. D Biol. Crystallogr. 66, 486–501 (2010).

